# A Closed-Form Expectation for Intra-Strand Parity Indices and the Limits of Their Use as G-Quadruplex Descriptors

**DOI:** 10.64898/2026.12.22.775966

**Authors:** Arjun Arya, Heli Pancholi, Bhaskar Datta

**Affiliations:** Department of Biological Sciences & Engineering, Indian Institute of Technology Gandhinagar, Gandhinagar 382355 Gujarat India; Department of Chemistry, Indian Institute of Technology Gandhinagar, Gandhinagar 382355 Gujarat India

**Keywords:** G-quadruplex, intra-strand symmetry, Chargaff parity, null distribution, sequence descriptors

## Abstract

Intra-strand parity indices compare the frequency of a short word with that of its exact reverse. A ratio-form index subtracts the summed absolute difference between paired words, over their summed total, from unity. While such indices serve as sequence descriptors, the expectation of a ratio-form index as a function of length and composition has had no closed form. We derive that expectation, with large-sample limit E[nMSI] → 1 − C/√N and a composition-dependent constant for sliding windows, so a fixed cut-off encodes length and composition as much as symmetry. The numerator counts only words that differ from their reverse: a word that is its own reverse, such as GGG, does not contribute anything and enters only by displacing scored words from the denominator. Separately, a mutant benchmark whose base composition shifts with the mutation cannot establish that a descriptor registers folding. We develop these results through the mirror symmetry index (MSI) and its non-palindromic form (nMSI), which we had proposed as G-quadruplex (G4) correlates with fixed cut-offs. Composition alone reproduces their association with quadruplex propensity, almost entirely for MSI and partly for nMSI, and the reported concordance of wild types over abolished mutants reflects composition rather than folding. In a complete in silico mutagenesis of 538 putative G4 sequences, concordance varies widely with convention, and once substitutions are matched in placement, tract length and flanking bases, no sequence score separates consensus-retaining from consensus-abolishing variants. The index separates long coding from non-coding sequence, no better than the Fickett statistic, but cannot locate the reading frame, and at G4 lengths registers guanine tracts only weakly and inversely.

## Introduction

Chargaff’s second parity rule, namely that complementary oligonucleotides occur at near-equal frequencies within a single strand, holds across essentially all double-stranded genomes and extends to words of considerable length (1–4). Unlike the first rule, the parity rule has no explanation in base pairing. Neutral accounts attribute it to inversions and inverted transpositions accumulated over evolutionary time (5), and selective accounts to the utility of inverted repeats (6). Reverse-complement symmetry is a statement about the duplex, whereas exact-reverse symmetry is a statement about one strand in isolation. Since a single strand is what folds, the exact-reverse relation is the more natural candidate for carrying information about intramolecular structure.

G-quadruplexes (G4s) are attractive structures in this context. They are built from stacked guanine tetrads held by Hoogsteen hydrogen bonding and stabilised by monovalent cations, and an intramolecular G4 requires four guanine tracts separated by three loops (7). Genome- and transcriptome-wide mapping has established that G4s form widely in DNA and RNA in vitro (8,9) and in human cells, where they are concentrated at promoters and regulatory chromatin (10), and they regulate transcription, translation and replication (11). Computational surveys place many more in long non-coding RNAs (12,13). The computational prediction of G-quadruplexes rests on consensus patterns such as the Quadparser expression (14,15) and on scoring schemes such as G4Hunter (16). While both are defined by G-richness and G-tract structure, they remain incomplete since sequences with two-guanine tracts, long loops or bulges fold stably while failing a strict consensus (16–19). A descriptor of sequence order that is independent of base composition would be of considerable value, because composition covaries with quadruplex propensity and with most other genomic variables.

Parity indices appeared to offer such a descriptor. They share a common ratio form, in which the difference in frequency between the two members of each word pair is divided by their combined frequency and the result is subtracted from unity. The S_1_ index pairs a word with its reverse complement (4), and an exact-reverse measure over mutually symmetric triplets separates coding from non-coding sequence (20). The statistical behaviour of such indices, however, has not been fully characterised. Afreixo and colleagues have quantified word symmetry beyond an independent-nucleotide expectation (22–24), and the moment theory of word counts is long established (25), but no closed form has been available for the expectation of a ratio-form index as a function of sequence length and composition. Because the index is a sum of absolute differences divided by a total, it rises with the number of words counted, so a fixed cut-off encodes a length as much as a symmetry, and significance judged by composition-preserving shuffles carries little power on short G-rich motifs.

These questions arise concretely in the use of exact-reverse symmetry as a quadruplex descriptor. Motivated by the hypothesis that intra-strand trinucleotide symmetry might accompany quadruplex folding, we recently suggested two exact-reverse variants for quadruplex sequence, the mirror symmetry index (MSI) and its non-palindromic form (nMSI) (21). In those initial assessments, 12 of 14 promoter quadruplexes scored higher on MSI than their abolished mutants (sign test p = 0.0065), and the cut-off nMSI ≥ 0.50 separated experimentally confirmed quadruplexes from non-forming sequences with 77.8% sensitivity and 100% specificity, while MSI ≥ 0.80 was used to characterise the promoter panel; the thresholds were chosen by inspecting the same data. These indices, and by extension other symmetry indices, provide a concrete and well-specified case in which to work out the general behaviour above and to ask what such a descriptor can and cannot register.

Here we address three questions about ratio-form parity indices and answer each through MSI and nMSI. First, we derive the expectation of the index in closed form as a function of sequence length and composition. Second, we characterise the kernel of an exact-reverse measure: the numerator consists only of differences between distinct paired words, so a word that is its own reverse, such as GGG, does not contribute anything to it and reaches the index only by displacing scored words from its denominator. Third, we ask what follows for benchmarks in which the comparison sequences differ in base composition. We examined four kinds of evidence for the indices as quadruplex descriptors: a fixed cut-off, a correlation with quadruplex propensity, the comparison of wild-type quadruplexes with abolished mutants, and the separation of experimentally confirmed from non-forming sequences. For the comparison of wild-type quadruplexes with abolished mutants, we carried out a complete in silico mutagenesis of 538 putative quadruplex sequences under eight declared conventions and asked whether any sequence score, a parity index or G4Hunter, distinguishes abolition from the placement of the substitutions that cause it. As a contrasting feature we examined the reading frame, built from words that are mostly not their own reverses, and we used human chromosome 21 to ask why real sequence departs from the closed form. We framed two outcomes as predictions. Firstly, that the index should register reading frame strongly in long coding sequence, and secondly that it should not distinguish an abolishing from a non-abolishing placement of the same substitutions while a score that reads guanine tracts would. The first prediction was partially correct as the index separates long coding sequence strongly but does not locate the frame. The second could not be tested as framed, because with run-based folding labels no score could separate consensus-retaining from consensus-abolishing variants once placement, the length of the tract hit and its flanking bases were matched.

## Methods

### Sequence Datasets

Three collections of quadruplex and putative quadruplex sequences were assembled. The G4Hunter reference set comprises the 298 G4-positive sequences of Bedrat, Lacroix and Mergny, that is, the set compiled to develop and calibrate the G4Hunter algorithm (16). Four of its sequences contain a character other than A, C, G or T (three RNA sequences written with U and one containing N) and were excluded from every analysis except the check of the implementation against stored values, leaving 294. The A549 motif set comprises every canonical motif annotated on the guanine strand in the genome-wide G4P-ChIP-seq peak table for human A549 cells (26), which lists the 43,752 peaks with at least fivefold enrichment (hg19) and annotates within each peak every motif of four or more guanine tracts of at least three bases separated by loops of at most seven nucleotides. There are 23,045 such motifs (22,670 distinct sequences) from 14,005 peaks on all 24 chromosomes. Five motifs that are a single uninterrupted guanine run have no defined nMSI, leaving 23,040 for the A549 analyses. The first 300 in table order, all from chromosome 1 and 16–68 nt long (the A549 G-rich set), are the A549 members of the pooled mutagenesis experiment below, which was repeated on the 22,318 eligible A549 motifs (Supplementary Methods S1). The oncogene-promoter panel comprises 14 experimentally characterised promoter quadruplexes drawn from the primary literature, namely those of c-MYC, VEGF, BCL2, HIF-1α, KRAS, BCR, c-KIT, MET, CARD11, ACC1, HRAS, ATG7, MDM2 and ARID1A, as compiled in our initial studies (21). The promoter sequence motifs had each been compared with a G4-abolished mutant carrying two to twelve substitutions. Those 14 pairs are used here only to test that comparison against its own null (Supplementary Methods S2 and Supplementary Table S1). The only sequences whose folding status was established experimentally rather than by a sequence rule comprise these 14 quadruplexes, the MYC, GPX4 and CLIC4 quadruplexes of the published wild-type/mutant pairs (27,28) (folding of the set established by CD, NMR or G4-ChIP-qPCR) and five non-forming mutants (MYC MUT, MUT CORE and MUT MIN by CD; mutGPX4 and mutCLIC4 by G4-ChIP), 17 folding and 5 non-forming sequences in all (the KRAS swap construct of that set is not reproduced here; Supplementary Methods S3). For the mutagenesis experiment these collections were pooled and restricted to sequences of at least 16 nt carrying four or more guanine tracts of length three or more, so that a quadruplex could in principle be abolished. In total, 229 reference-set, 295 A549 and 14 promoter sequences satisfied this criterion, giving *n* = 538 sequences in total (Supplementary Table S2).

### Annotated Coding Sequence

Coding sequences (CDS) and their non-coding controls were taken from the Drosophila melanogaster gene-structure files distributed with the AUGUSTUS gene finder (29) in its public repository (github.com/Gaius-Augustus/Augustus, commit 220e5a6): for chromosome 2L, examples/chr2L/genes.gb.train and genes.gb.test (492 loci), and for chromosome 2R, docs/tutorial/results/genes.gb (586 loci), which the AUGUSTUS tutorial builds from spliced alignments of FlyBase proteins. These are GenBank records in which each gene carries a CDS feature with exon coordinates and its flanking sequence. The exon structures are inferred by alignment or gene prediction, so the intron and flank negatives inherit any error in them. Each CDS was spliced, placed on the coding strand and stripped of an annotated terminal stop codon, and was retained if it comprised a whole number of codons, began with ATG, contained only ACGT and carried no in-frame stop. After removal of two exact duplicates, this left 1,076 sequences of 40 to 5,522 codons (median 386.5). The negative set comprises the introns and the 5′ and 3′ flanks of the same loci, 2,952 pieces of at least 120 nucleotides. The frame-resolved index is nMSI over the non-overlapping trinucleotides of the annotated frame, that is over the codons, and the frame-free index is nMSI over all overlapping trinucleotides of the same sequence. Within each open-reading-frame bin every coding sequence was paired with a non-coding window of exactly its own length, cut at a random offset from a randomly chosen piece. The draw was repeated 200 times and AUCs are means over draws. Fickett’s position-asymmetry statistic (the positional component of TESTCODE) and a hexamer log-likelihood ratio were reimplemented from their definitions (30,31), the hexamer model being fitted within each training fold and scored out of fold. For the comparison of Fickett’s statistic with the symmetry features, 660 coding sequences drawn at random with a fixed seed were each paired with a window of their own length and analysed by L2-regularised logistic regression with five-fold stratified cross-validation.

### Human Chromosomal Sequence

Chromosome 21 of the GRCh38 primary assembly was taken from Ensembl in its unmasked form (46,709,983 bp) (32). Clean sequence was defined as the maximal runs of unambiguous A, C, G and T. The repeats were not masked, so that they enter the analysis as part of the genomic background, and the window, GC and CpG, and quadruplex analyses of chromosome 21 were repeated on the soft-masked sequence with the 56.8% of non-gap bases annotated as repeats treated as unclean (Supplementary Table S3). The motif-window comparison and the deficit decomposition were not repeated on the soft-masked sequence (Supplementary Tables S4 and S5). Seven hundred windows were sampled at random within clean sequence at each of six lengths from 60 to 3,000 nucleotides, and the clean sequence was tiled into 133,601 non-overlapping 300-nucleotide windows. Quadruplex density was the fraction of positions covered, on either strand, by a permissive quadruplex motif: four runs of two or more guanines separated by loops of one to seven nucleotides, (G≥2 N1–7)3 G≥2, implemented as the regular expression (G{2,}[ACGT]{1,7}){3}G{2,} and its cytosine-run complement. This pattern relaxes the canonical Quadparser consensus of four runs of at least three guanines (G≥3) to runs of at least two and so admits the shorter G-runs and two-tetrad quadruplexes that a strict consensus misses. CpG under-representation was (f(GpC) − f(CpG))/(f(GpC) + f(CpG)). Each window was compared with the closed-form baseline for its own length and composition, with the sliding-window correction, and z-scores used a standard deviation from 400 simulated independent-base sequences at that length and composition (rounded to 0.01).

### Computation of the Parity Indices

Let *f*(*w*) denote the number of times the trinucleotide *w* occurs in a sequence, and rev(*w*) the same word read backwards, such that rev(GGA) = AGG. Of the 64 trinucleotides, 16 read identically in both directions, namely those whose first and third bases match. These are referred to throughout as self-reverse. The remaining 48 form 24 pairs. The non-palindromic mirror symmetry index is computed using Eq. 1:

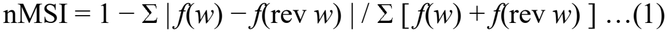

with both summations running over the 24 pairs. Here palindromic indicates self-reverse rather than being equal to its own reverse complement. The terms index and measure are used interchangeably throughout. In contrast to nMSI, MSI retains the self-reverse words in the denominator, each contributing 2f(*w*). Its denominator is N plus the number of self-reverse words, and its baseline is not on the scale of that of nMSI. Throughout, N denotes the number of words counted: N = L − 2 for a sliding window over a sequence of length L, and N ≈ L/3 for one reading frame counted without overlap. Sequences containing any non-ACGT character were excluded from analysis. The reference implementation reproduces the MSI and nMSI values computed, for all 298 sequences of the G4Hunter reference set and one stored shuffle of each, with our original implementation of the indices to machine precision (maximum absolute difference 5.55 × 10 ¹ over the 1,192 values, Supplementary Methods S4 and Supplementary Table S6).

### Closed-Form Baseline

The closed-form expectation was evaluated by averaging the binomial mean absolute deviation over the distribution of pair totals, using a log-space evaluation of the mass function, summing across the 24 non-self-reverse pairs and dividing by the expected number of non-self-reverse words. The exact expectation for non-overlapping counts, used to check the closed form, instead conditions on that number (Supplementary Methods S5). The asymptotic constant *C* was evaluated as described in the Results & Discussion section. Monte Carlo validation used independent-base sequences at the stated composition, with the number of replicates given alongside each comparison. The overlapping-scan constant κ was fitted by least squares at each sequence length and summarised as the median over lengths (Eq. 4 and Table 2), or by a single least-squares fit across lengths, as stated alongside each value (Supplementary Table S7).

### Implementation of G4Hunter and Quadparser

The two G4-prediction scores are based on different metrics. The Quadparser consensus is a pattern-matching rule that returns a yes/no verdict on whether a sequence contains the canonical motif of four guanine tracts. The Quadparser score is used here as the run-based folding label. G4Hunter returns a continuous per-sequence propensity score that grades how strongly guanines are gathered into runs and is used as a graded comparator and positive control. Both were reimplemented from their published definitions so that the resulting classification would be internal to this work rather than inherited. G4Hunter assigns each base a score equal to the length of the homopolymer run to which it belongs, capped at four. The score is signed positive for guanine runs and negative for cytosine runs, so that its average over a sequence measures how strongly guanines are gathered into runs on one strand relative to the other (16). The present implementation reproduces the published values exactly on the standard reference sequences, returning 1.714 for the human telomeric repeat against 1.71 published and 2.593 for the c-MYC Pu27 motif against 2.59, and reproduces stored per-sequence scores for the reference set with a correlation of 1.000000. The Quadparser consensus was implemented as four guanine tracts of at least three guanines separated by loops of one to seven nucleotides (14).

### Mutagenesis Conventions

Each sequence was mutated under eight declared conventions spanning the substitution designs in general use for abolishing G4 formation: (i) G→T, G→A or G→C at the central guanine of every tract, taking the 3′-side member of the central pair when the tract was of even length; (ii) G→T at the 5′ and 3′ guanine of every tract; (iii) G→T at the centre of two tracts only; (iv) replacement of an entire tract by thymine; and (v) a whole-sequence scramble as a reference control (Supplementary Methods S6). Schemes (i)–(iv) constitute the seven designed conventions, the three central-guanine substitutions being counted separately, and the scramble is the eighth. The substitution design ensures that every pair is length-matched. A mutant entered the analysis only if it both failed the canonical Quadparser consensus and scored lower on G4Hunter than its wild type. Such sequences are termed verified abolitions only in such a computational sense. Under the seven designed conventions the second criterion does not remove anything, because any guanine substitution lowers G4Hunter. Under the scramble it removes 132 of 412 consensus-negative mutants (Supplementary Table S8). The analysis comprised 3,717 wild-type/mutant pairs, 377 to 536 per designed convention and 280 under the scramble. Because G4Hunter falls with every guanine substitution, its concordance in every pair is a check of the pipeline rather than independent evidence that folding is lost. Inclusion required four or more guanine tracts rather than a consensus-positive wild type. Of the 538 wild types, 40 already fail the consensus because a loop exceeds seven bases. Every nMSI result was recomputed without their 304 mutants (Supplementary Table S9).

### Shuffle Models

Mononucleotide-preserving shuffles were generated by uniform permutation, and dinucleotide-preserving shuffles by the Altschul–Erickson Eulerian-path construction, which holds all sixteen dinucleotide counts and both terminal bases exactly (33). Neither shuffle model provides a safe default for paired comparisons. Shuffle and bootstrap counts for each analysis are listed in Supplementary Methods S7.

### Statistical Analysis

Rank correlations are Spearman’s ρ. Tests of whether a wild type outscores its abolished mutant are one-sided in that direction, so that a p-value near 1 indicates that concordance fell below the null. All other p-values are two-sided. Significance is assessed at α = 0.05 without correction for multiple testing. Motifs from the same A549 peak and neighbouring chromosomal windows are not independent, so p-values on those sets are descriptive. Partial correlations are the Spearman correlation between the residuals of the two ranked variables after each is regressed on the ranked covariate. Classifiers separating real from shuffled sequence are L2-regularised logistic regressions (inverse regularisation strength 1, balanced class weights) evaluated by five-fold cross-validation grouped by source sequence and repeated ten times. AUCs are the Mann-Whitney statistic scaled to the unit interval. Where observations are nested within source sequences, bootstrap intervals are formed by resampling whole sequences. The pooled AUC ranks every real value against every shuffled value in the set, and includes differences between sequences. The percentage of its own shuffles that each sequence outscores, averaged over sequences, instead compares each sequence only with its own shuffles. The accompanying Wilcoxon signed-rank test compares each real value with the mean of its own shuffles (A549 motifs) or each sequence’s fraction of its own shuffles outscored against one half (538 wild types). For wild-type/mutant pairs which differ in base composition and are near-identical, the null was built from the pair itself. The aligned pair was shuffled as one sequence over the sixteen symbols (wild-type base, mutant base), uniformly or by the Altschul–Erickson construction over that alphabet, so that the null pair keeps both compositions and the same substitutions. Concordance, with ties counted as one half, was referred to the exact three-outcome tail computed from each pair’s own probabilities. The sign test on untied pairs compares concordance against a null probability of one half. The construction, its check against the binomial sign test and the sensitivity of the tails to estimation error and to systematic misspecification are given in Supplementary Methods S8 and Supplementary Table S10.

### Additional Tests of the Kernel Account

The remaining analyses are specified in Supplementary Methods S9. In the matched-placement test, the same substitution, at the same tract position and with the same new base, was applied to every combination of one or two tracts within each consensus-positive wild type. We then computed q = P(score of a consensus-retaining variant > score of a consensus-abolishing variant), with ties counted as one half. q was also computed in two more restrictive ways. In the first, each abolishing variant was compared only with retaining variants whose hit tracts have the same lengths. In the second, it was compared only with those whose hit tracts also have the same bases immediately 5′ and 3′ of each tract. In the kernel decomposition, trinucleotide counts were split into three sets: (i) the signed pair differences; (ii) the non-self-reverse fraction, the normalised denominator of nMSI; and (iii) the self-reverse counts and pair sums discarded by the numerator. Each set was used in the classifier that separates real sequence from its shuffles, for the 538 putative quadruplex sequences and for matched chromosome 21 fragments without a quadruplex motif. For the length analysis, coding sequence was cut into in-frame fragments of 8 to 60 codons, chromosome 21 windows with and without a motif were matched on GC content, and mirror repeats and guanine tracts were planted in random sequence of 25 to 60 nt. The chromosome 21 deficit was split, within GC bins, into reversible memory, first-order non-reversibility and a residual by simulating independent-base, reversible and unconstrained first-order backgrounds.

## Data and Code Availability

All analysis code, the mutagenesis pipeline and the per-pair output tables are available at https://github.com/bdatta-codes/parity-kernel, with an archived release deposited at Zenodo under DOI 10.5281/zenodo.24099675.

## Results & Discussion

### Word-Reverse Equality Is Exactly Free of Composition and Survives Any Reversible Background

The reverse-complement index S and word lengths of four and five are described in Supplementary Methods S10. Since rev(*w*) consists of the same bases as *w* in a different order, the two words have identical composition and, under any model that draws bases independently and identically, P(*w*) = P(rev *w*) exactly. This equality is broken by position-specific composition, as within a codon. A numerical check over GC contents from 0.10 to 0.90 with strong skews found no difference beyond machine precision. The expected signed difference within each pair is therefore zero under every compositional background. The expected value of the index depends on the pair probabilities P(*w*) and is not composition-free (Eq. 3).

The equality between P(*w*) and P(rev *w*) does not require independent bases and survives under any reversible background. Suppose a first-order Markov chain with stationary distribution π and transition matrix T is reversible, so that π(i)T(i,j) = π(j)T(j,i). For a chain started from π, detailed balance then gives P(*w*) = P(rev *w*) exactly at any word length. For trinucleotides, the largest discrepancy was 1.4 × 10□¹□ over 400 random reversible chains, against 9.0 × 10⁻² for 400 unconstrained chains. What can make a word and its reverse unequally likely in a real genome is not memory as such but memory that runs differently in the two directions. Reversible memory can nevertheless move the expected index in either direction, by changing how probability is spread across pairs and making successive words dependent. At uniform composition and 300 nt, a chain with strong run memory gave a mean nMSI of 0.761 and one that never repeats a base gave 0.822, against 0.778 for independent bases (Supplementary Methods S11).

### The Kernel of a Parity Index

Every term in the numerator of Eq. 1 is a difference between two distinct words. A word that is its own reverse does not contribute anything to the numerator, however abundant it may be, because its difference from its partner is zero. Its abundance reaches nMSI only by reducing the number of scored words in the denominator. Sixteen of the 64 trinucleotides are of this kind, and the guanine-tract word GGG is among them (Figure 1A).

**Figure 1.**
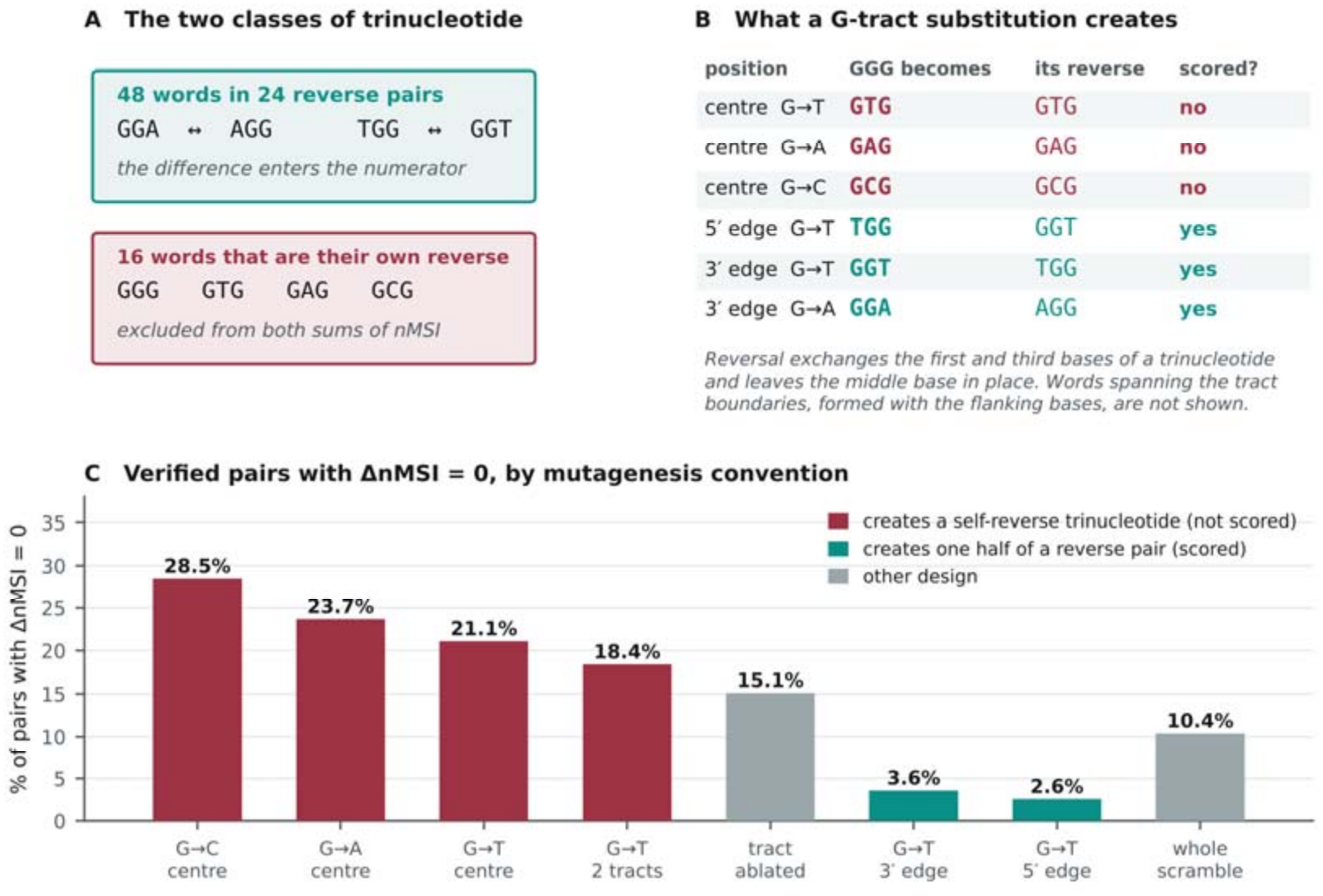
Trinucleotide classes under reversal and the words created by substitutions in a guanine tract. (A) The two classes of trinucleotide: the 48 words that form 24 pairs with a distinct reverse, and the 16 self-reverse words, among them GGG. (B) The trinucleotide produced from GGG by a substitution at its centre or at either edge, its reverse, and whether it enters the index. (C) Percentage of the 3,717 verified wild-type/mutant pairs for which nMSI is identical in the wild type and its consensus-abolishing mutant, by mutagenesis convention. The colours indicate the class of trinucleotide created by the substitution.

The index is not blind to sequences that contain self-reverse words based on contribution from loop bases and tract boundaries. Let f be the count vector over the 64 trinucleotides. nMSI depends on f only through the 24 signed differences d(*w*) = f(*w*) − f(rev *w*), one for each pair, and the total b of non-self-reverse words. Changes in the self-reverse counts, and changes in how b is shared among the pairs while the differences are held fixed, lie exactly in the kernel of that map and cannot alter nMSI. Self-reverse words affect nMSI only through the length of the sequence. At fixed length, every additional self-reverse word displaces a scored word and lowers b. For this reason alone, two 24-nt sequences of identical composition and identical pair differences can differ in nMSI by 0.17 (Supplementary Methods S9). The index cannot register any feature carried by self-reverse words, beyond the scored words they displace. In MSI the self-reverse words also enter the denominator, so their abundance dilutes the index without ever contributing to its numerator. However, lengthening GGG to GGGG does change MSI. Under the reverse-complement pairing of S no trinucleotide is self-paired and GGG is an ordinary member of the pair GGG↔CCC. The kernel argument thus concerns nMSI, and the numerator of any exact-reverse index, rather than every parity index.

This consequence can be checked one mutation at a time. Reversal exchanges a trinucleotide’s first and third bases and leaves the middle base fixed, so a trinucleotide is self-reverse precisely when its first and third bases agree, and every substitution at the central position of GGG produces a self-reverse word: G→T gives GTG, G→A gives GAG, and G→C gives GCG, all three of which are their own reverses (Figure 1B). The index excludes them from both numerator and denominator, so that a centre substitution swaps one excluded word (GGG) for another and leaves no trace at the word centred on it. It also changes the two words that span the substituted base and its flanks, xGG and GGy becoming xGT and TGy for flanking bases x and y; whether the index changes is decided by these boundary words. For a tract of exactly three guanines, the number of scored words is unchanged unless a flank equals the substituted base. The index is then unchanged exactly when the old and the new boundary words, together with their reverse partners elsewhere in the sequence, leave the sum of absolute pair differences as it was. If a flank equals the substituted base, the boundary word xGT with x = T, or TGy with y = T, is itself self-reverse, and the count of scored words changes. In tracts of four or more guanines a centre substitution also creates scored words (GGGG becomes GGTG, which contains GGT). Thus, the self-reverse word is neither necessary nor sufficient for a tie. It removes the change at the centred word, and the outcome is decided elsewhere. A substitution at either edge of the tract has the opposite effect. G→T at the 5′ position of a tract converts the self-reverse GGG into the scored word TGG, whose partner GGT is typically absent from a G-rich sequence. The count of scored words rises, the pair is maximally unbalanced, and the single base change makes a substantial contribution to the numerator.

This arithmetic bears directly on the wild-type-versus-mutant comparison. Because each placement of the abolishing substitutions creates a different set of scored words, the index must respond to the mutagenesis convention, which the experiment below quantifies.

### A Closed-Form Expectation Under an Independent-Base Background

Three obstacles stand in the way of an algebraic expectation for an index of this form. First, the distribution of word counts shifts with every sequence’s own base composition. Second, the measure captured by the index is built from absolute differences, which are difficult to average analytically. Third, a sliding window counts words that share letters with their neighbours, so that the counts are not independent. The three subsections below treat these in turn, the last through the overlap constant κ.

#### Removing composition

Base composition is not the quantity of interest, yet it governs the counts and differs for every sequence. The two members of a pair are counted together, and their combined total is written as *m* = *f*(*w*) + *f*(rev *w*). That total divides between the two words according to a binomial distribution with probability one half. This holds exactly because the two words are equally likely under every base composition. Thus, the pair total carries information about composition but none about symmetry. Conditioning on the pair total removes this dependence on composition without approximation.

#### Averaging an absolute difference

The equal split of each pair reduces the second obstacle to a classical result. The expected absolute difference within a pair is the mean absolute deviation of a symmetric binomial. This relationship originates from De Moivre and is given by Eq. 2:

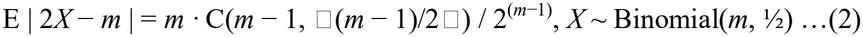

Since *D* = 2*X* − *m* has mean zero and E[*D*²] = *m* exactly, the variance of the absolute difference is Var(|*D*|) = *m* − MAD(*m*)². Checked against direct enumeration of the binomial for *m* up to 55, Eq. 2 is identical in exact rational arithmetic, and its floating-point implementation agrees to a relative error below 6 × 10^−14^. The aggregation step is not derived here, because the 24 pair totals are multinomially coupled and the index is a ratio. A first-order approximation is nonetheless possible, because the absolute differences are independent given the pair totals. The standard deviation of the index itself is obtained by simulation. The framework remains empirical in this regard along with the finite-length part of the overlap constant κ introduced below.

Averaging the mean absolute deviation over the possible values of *m*, which follow a binomial distribution with *N* draws and probability P(*w*) + P(rev *w*), and summing across the 24 pairs gives the expected numerator. The expected denominator is *N* multiplied by the share of probability carried by non-self-reverse words. We take the ratio of the two expectations, which is the leading term of the standard approximation for the expectation of a ratio. The approximation is accurate here because the coefficient of variation of the denominator falls as 1/√*N*, such that the correction is of order 1/*N*.

#### The large-sample form

For large samples the binomial mean absolute deviation approaches its Gaussian value, √(2*m*/π), and the expression collapses to Eq. 3:

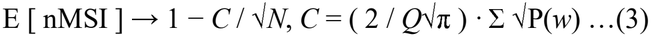

where *Q* is the share of probability in the denominator and the summation runs over the 24 pairs. At uniform base composition *Q* = 0.75 and *C* = 4.514. Each pair of words accumulates a running difference as the sequence is read, and the expected size of that difference after *m* steps grows as √*m* rather than as *m*. The numerator grows as √*N* while the denominator grows as *N*, and the index climbs towards unity at a rate of 1/√*N*. Most of the apparent symmetry of a long sequence is consequently the averaging-out of chance fluctuations and is not evidence of any underlying organization.

Two consequences follow. The baseline is not a constant, but a rising function of how much sequence was read, implying that no fixed number can carry a fixed statistical meaning across lengths. Furthermore, because the expression is explicit, the baseline can be obtained for any sequence from its length and base composition alone, instantly and without simulation.

### Monte Carlo Validation and the Overlapping-Scan Constant

When words are counted without overlap, they follow a multinomial distribution exactly. For a frame-resolved index the only remaining approximation in the closed form is the ratio of expectations, whose error is of order 1/*N*. Given *b*, the denominator is fixed and each pair total is binomial, so the expectation can also be computed exactly (Supplementary Methods S5). We compared both with the mean index over 400,000 random sequences under the same independent-base model at uniform composition, at sample sizes from 10 to 500 words (Table 1, Figure 2A). The exact expectation agreed with simulation at every size, within 1.6 Monte Carlo standard errors. The closed form exceeded it by 0.0041 at *N* = 10, 0.0015 at *N* = 50 and less than 0.001 from *N* = 100. The closed form is used as the baseline throughout, and the sliding-window constant κ introduced below is fitted relative to it.

**Table 1.** Baseline of the frame-resolved index with words counted without overlap at uniform base composition: the closed form (a ratio of expectations), the exact expectation and the mean over 400,000 simulated sequences, whose standard errors are 0.0003 or less.

| ***N* words** | **10** | **20** | **30** | **50** | **100** | **200** | **500** |
|---|---|---|---|---|---|---|---|
| Closed form | 0.1245 | 0.2290 | 0.3086 | 0.4203 | 0.5675 | 0.6872 | 0.7997 |
| Exact | 0.1204 | 0.2259 | 0.3062 | 0.4188 | 0.5668 | 0.6870 | 0.7997 |
| Simulated | 0.1206 | 0.2261 | 0.3062 | 0.4190 | 0.5669 | 0.6869 | 0.7997 |
| Closed form − exact | +0.0041 | +0.0031 | +0.0024 | +0.0015 | +0.0007 | +0.0003 | +0.0001 |

**Figure 2.**
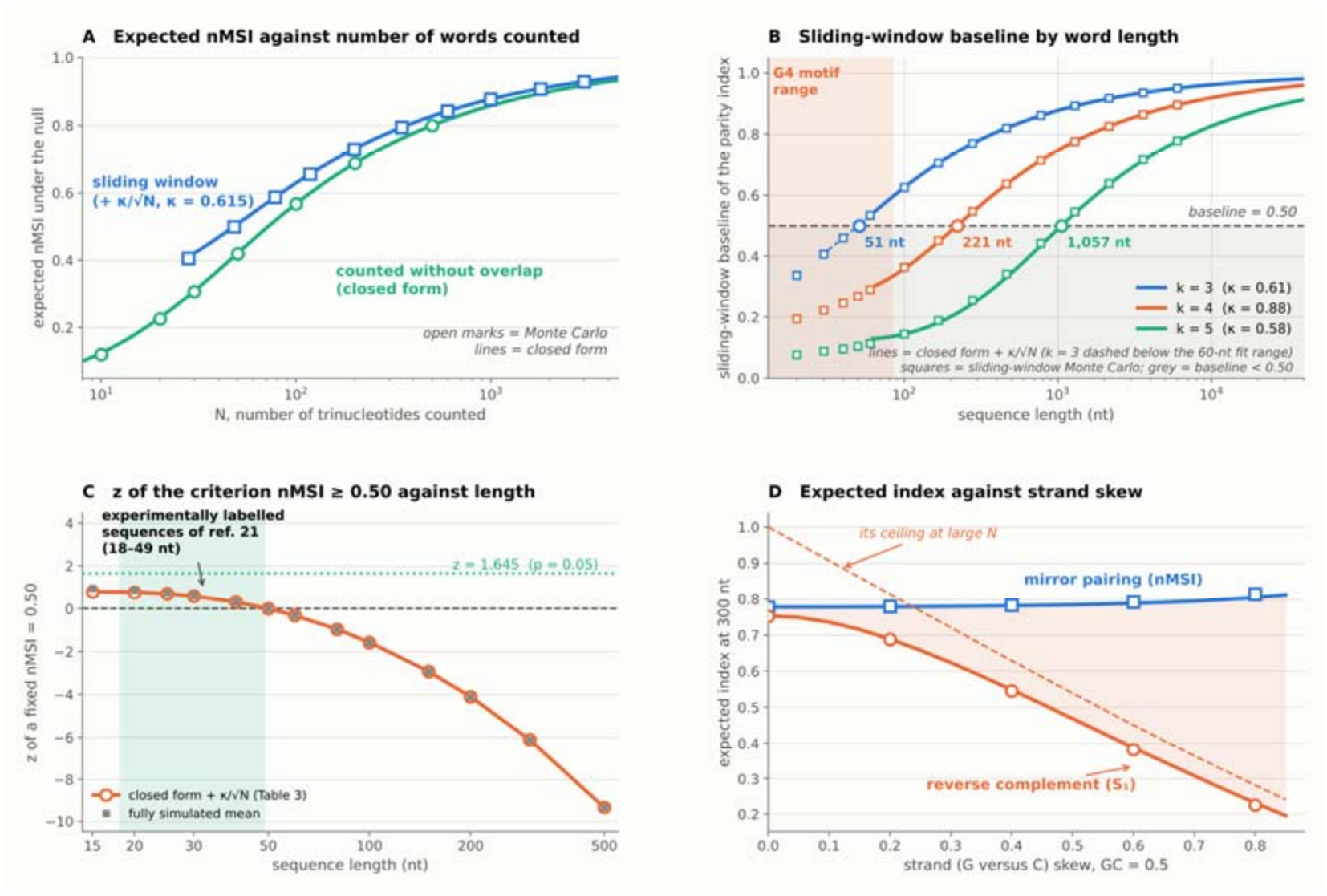
The closed-form baseline. (**A**) Expected nMSI under a random-sequence baseline plotted against the number of trinucleotides counted, for two counting schemes distinguished by colour: non-overlapping counts (green) and a sliding window (blue, including the overlap term κ/√N, κ = 0.615). For each scheme the solid line is the closed form and the open marks are Monte Carlo estimates lying on it. (B) Sliding-window baseline against sequence length at word lengths 3, 4 and 5, with the length at which each reaches 0.50 marked. The orange band is the 13–85 nt length range of the quadruplex sequences analysed here and the grey band the region below 0.50. (**C**) A fixed nMSI ≥ 0.50 criterion expressed as a z-score against a length-matched baseline at uniform composition. The shaded band marks the 18–49 nt range of the experimentally labelled sequences, among the data on which that criterion was chosen. The dotted line marks z = 1.645 (one-sided p = 0.05). Grey squares give z against the fully simulated mean, which differs from the line only below 30 nt. (D) Expected index at 300 nt against strand skew, for the mirror and reverse-complement pairings, with the large-N upper bound of S dashed.

A sliding window produces a different sampling scheme. Consecutive trinucleotides share two of their three letters, so that the counts carry less information than the same number of independent draws would, and the observed imbalance is smaller than an independent-draw model would predict. Because the shortfall itself falls off as 1/√*N*, a single constant absorbs it across the whole range of lengths, as given by Eq. 4:

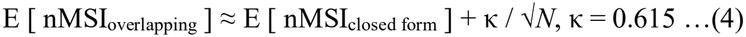

Thus, the effective constant for a sliding-window scan is C′ = C − κ = 3.899. This asymptotic form is only a summary, and at the lengths of quadruplex motifs the closed form at N plus κ/√N must be used. Taken as the median of the values fitted separately at ten sequence lengths from 30 to 3,000 nucleotides (60,000 simulated sequences per length), κ = 0.615, and this single adjustment reproduced the simulated baselines with a root-mean-square residual of 0.0014. A least-squares fit across the same lengths gave 0.605. The fitted value depends slightly on the range: over 60 to 6,000 nucleotides a least-squares fit gave 0.614, with a residual of 0.0001 (Supplementary Table S7), and on short sequences of 20 to 60 nucleotides at uniform composition it was 0.605 (Table 2). These values agree to within 0.010, which moves the baseline by less than 0.002 at 30 nucleotides. The large-N value of κ can also be derived. Under independent bases, the signed difference of each pair over a sliding window is a sum of overlapping indicators. Its per-position variance follows from the classical moments of overlapping words (25). The resulting κ∞ = 0.618 at uniform composition agrees with the fitted values, which lie slightly lower because they also absorb finite-length terms (Supplementary Methods S10).

**Table 2.** The overlap constant κ across base composition on short sequences. Each entry is the median over lengths of 20, 40 and 60 nt of κ fitted from 100,000 simulated sequences per length, followed in brackets by its large-N value κ∞ derived in closed form. Skew is the excess of G over C within the GC fraction.

| **GC content** | **skew 0.0** | **skew 0.4** | **skew 0.8** |
|---|---|---|---|
| 0.20 | 0.767 (0.796) | 0.775 (0.804) | 0.800 (0.828) |
| 0.35 | 0.642 (0.656) | 0.656 (0.676) | 0.703 (0.740) |
| 0.50 | 0.605 (0.618) | 0.632 (0.651) | 0.740 (0.762) |
| 0.65 | 0.637 (0.656) | 0.690 (0.701) | 0.862 (0.877) |
| 0.80 | 0.763 (0.796) | 0.835 (0.857) | 1.120 (1.145) |
| 0.90 | 0.965 (1.008) | 1.056 (1.089) | 1.490 (1.539) |

The sliding-window correction depends on composition much more strongly than the closed form does. Refitting κ at GC contents from 0.20 to 0.90 and skews from 0.0 to 0.8, taken as the median over lengths of 20, 40 and 60 nt (Table 2), gave values from 0.605 to 1.490 (0.54 to 1.52 at individual lengths). The derived large-N value κ∞ ranges from 0.618 to 1.539 over the same grid. The fitted values lie 0.011–0.049 below κ∞ because over 20–60 nt they also absorb finite-length terms. At the most extreme compositions they also absorb truncation at the maximum nMSI = 1, which affects about 27% of simulated 20-nt sequences at GC content 0.90 and skew 0.8. Because the correction enters as κ/√N, this spread shifts the predicted baseline by up to 0.209 at 20 nucleotides, more than the baseline standard deviation of about 0.19 at uniform composition. A single κ applied to short, GC-rich, G-skewed sequence moves the predicted mean downward and so inflates z for sequences above it. The closed form is hence computed exactly from composition for non-overlapping counts. For sliding windows, κ must be taken at the composition of interest, from κ∞ for long windows or by simulation for short ones. The value of 0.615, fitted over 30 to 3,000 nt at uniform composition, applies near uniform composition only.

The same derivation extends to the reverse-complement pairing of S and to words of four and five letters (Supplementary Methods S10 and Supplementary Table S7). Under the mirror pairing the two words stay exactly equally likely at every word length and composition. At 300 nt the expected index rises only slightly with skew (Figure 2D). The mirror line, drawn with the uniform-composition κ, lies slightly below the simulated value at the highest skew. Under the reverse-complement pairing it is biased, θ = P(*w*)/(P(*w*) + P(rc *w*)), so the expectation of S depends on strand skew. S varies by 0.558 across skews from 0 to 0.85 at GC content 0.50 and 300 nt. S climbs only to a maximum of 1 − Σ|P(*w*) − P(rc *w*)| that length of sequence cannot lift (Figure 2D). A reverse-complement index applied to a strand-skewed region reports the skew. Longer words need much more sequence, and a single overlap constant does not fit them suitably.

We required the baseline to reach 0.50 before the index was read. By bisection on the sliding-window baseline, the minimum sequence length was 51 nt at word length k = 3, 221 nt at k = 4 and 1,057 nt at k = 5 (Figure 2B and Supplementary Table S7, where direct simulation gave 50, 217 and 1,031 nt). Each additional letter in the word increases the required sequence length roughly four- to fivefold. The quadruplex sequences analysed here are 13 to 85 nucleotides in length, so that even the longest of them reach only 0.38 and 0.08 of the length the measure requires at k = 4 and k = 5 respectively, and most fall short of it even at k = 3. Taking 0.50 as a reference level rather than a test criterion, longer words are of little use for features of this size, since their baseline there lies far below any level at which an imbalance could be read. The reference level of 0.50 is itself a convention. At levels from 0.40 to 0.60 the same calculation gave 29 to 87 nt at k = 3, so these lengths indicate the scale of the requirement rather than a sharp threshold.

### What a Fixed Numerical Criterion Encodes

Expressing a fixed cut-off as a z-score against a baseline matched to sequence length, at uniform composition, reveals what such a criterion enforces (Table 3, Figure 2C). A criterion of nMSI ≥ 0.50 changes in stringency by more than ten standard deviations across the range of lengths to which such a measure might reasonably be applied. Within the 18 to 49 nt range of the experimentally labelled sequences, the criterion lies slightly above the uniform-composition baseline mean (z from about +0.8 near 20 nt to about 0 near 50 nt). The criterion is a weak filter over this range. Below 30 nt, the lower end of the range over which κ was fitted, the closed form plus κ/√N slightly overstates the simulated mean (0.355 against 0.338 at 20 nt, a z of +0.86, Figure 2C). However, those sequences are G-rich. At each sequence’s own composition, estimated as the mean nMSI of 2,000 shuffles of itself, the expected value already reaches 0.50 for 16 of the 22 (median 0.57 overall, 0.61 for the 17 folding sequences and 0.51 for the 5 non-forming ones, Supplementary Table S11). Beyond approximately 50 nt the criterion lies below the baseline mean. At 500 nucleotides a sequence would have to fall more than nine standard deviations below its baseline to fail it. In practice, almost no sequence of that length is excluded by the criterion. Applied to a long non-coding RNA (over 200 nucleotides), such a cut-off supplies no meaningful information. Applied across a range of lengths and compositions, a fixed cut-off reflects each sequence’s length, and for G-rich sequences its guanine content.

**Table 3.** A fixed nMSI ≥ 0.50 criterion expressed against a length-matched baseline at uniform base composition. The baseline mean is the closed form plus 0.615/√N; the baseline SD, and hence z, are from 200,000 simulated sliding-window sequences per length.

| **Sequence length (nt)** | **20** | **30** | **40** | **60** | **100** | **200** | **500** |
|---|---|---|---|---|---|---|---|
| Baseline mean | 0.355 | 0.411 | 0.459 | 0.534 | 0.626 | 0.729 | 0.827 |
| Baseline SD | 0.188 | 0.153 | 0.131 | 0.105 | 0.080 | 0.056 | 0.035 |
| z of nMSI = 0.50 | +0.77 | +0.59 | +0.31 | −0.32 | −1.57 | −4.11 | −9.34 |

A second caution concerns the shape of the null distribution, which is not always normal. On short, extremely GC-rich sequences the empirical null is far from normal. Across 20,000 composition-matched shuffles of each of the fourteen promoter quadruplexes the median skewness was −0.26, and 47.1%, 47.8% and 25.9% of the shuffles of VEGF, HRAS and ARID1A reached the maximum nMSI = 1.000 (Supplementary Table S12 and Supplementary Figure S1). Two baselines can be set against those shuffles. The first takes κ at each sequence’s own composition. For the three most G-rich sequences (ARID1A, HRAS and VEGF, 18–24 nt) it overshoots the simulation by 0.08 to 0.14 and exceeds the maximum of 1 for two of them, because there the index is truncated at 1 and far from its large-N regime. The independent-base model itself lies above the shuffle mean for twelve of the fourteen sequences (by up to 0.07) and has the larger standard deviation for all fourteen. This is because independent draws let the composition of a short sequence vary, whereas a shuffle holds it fixed, so z against the independent-base model is lower than against the shuffles for every sequence. Thus, the closed form is accurate for non-overlapping counts, dependable for sliding windows near uniform composition, and for short sequences of extreme composition must give way to the empirical null of the sequence’s own shuffles.

### Wild-Type-versus-Mutant Comparisons: A Complete Mutagenesis of 538 Putative Quadruplex Sequences

The kernel arithmetic predicts that the index should respond to the location of placement of a G4-abolishing substitution. We measured how large that response is on 538 putative quadruplex sequences drawn from the G4Hunter reference set, the A549 G-rich set and the oncogene-promoter panel. Each was mutated under eight declared conventions, with abolition predicted computationally. The 40 wild types that already fail the consensus are retained in Supplementary Table S13 for continuity. The following four results emerge from these comparisons.

First, the index frequently registers no change at all. Among centre substitutions, between 21.1% and 28.5% of verified abolitions changed nMSI by exactly zero when every tract was substituted, and 18.4% when only two tracts were (Figure 1C and Supplementary Figure S2). The same number of G→T substitutions placed at random guanines of the same sequence changed nMSI by zero in only 7.4% of cases. When the substitutions were placed at random outside the tracts (G→T at guanines, otherwise to a random base) or anywhere (to a random base), the figures were 7.9% and 4.6%. These controls used 20 draws per pair under the G→T centre convention, with 532 pairs and 526 for the outside-tract control, and the control mutants were not required to abolish the consensus. Across all 22,318 eligible A549 motifs the rate is lower, 9.4–11.6% for centre substitutions of every tract and 15.6% for two tracts, against 0.8–1.2% at the edges (Supplementary Table S14). The substitution created a self-reverse trinucleotide, which the index excludes, and the boundary words it created with the flanking bases exchanged one unpartnered word for another. The folding sequence and the abolished sequence received numerically identical scores. The self-reverse word alone does not guarantee the tie, because ties also arise without one. For example, 10.4% of whole-sequence scrambles leave the index unchanged. Among edge substitutions the corresponding figures are 2.6% and 3.6%, and for G4Hunter, applied to the same 3,717 pairs, the tie rate is 0.0%.

Second, the outcome is set by the mutagenesis convention. The proportion of pairs in which the wild type outscored its abolished mutant, ties counted as one half, ranged across the seven designed conventions from 53.1% under G→C at the tract centre to 81.1% at the 5′ edge, with the whole-sequence scramble at 43.8% (Figure 3 and Supplementary Table S13). Repeated on the 22,318 eligible A549 motifs it ranged from 59.8% to 89.7% between the same two conventions, with the scramble at 37.9% (Supplementary Table S14). The pooled 28-point spread is obtained from the same pool of 538 sequences, though the number of verified pairs differs by convention (377–536, with 27.7 points on the 354 sequences verified under all seven conventions). The spread arises only from a choice of convention that, in our verification scheme, does not determine whether the structure is predicted to fold. G4Hunter necessarily scored 100.0% under every designed convention, because every guanine substitution lowers it. Under the scramble, its 100.0% follows from the verification criterion, which requires G4Hunter to fall (68.0% before that filter, Supplementary Table S8).

**Figure 3.**
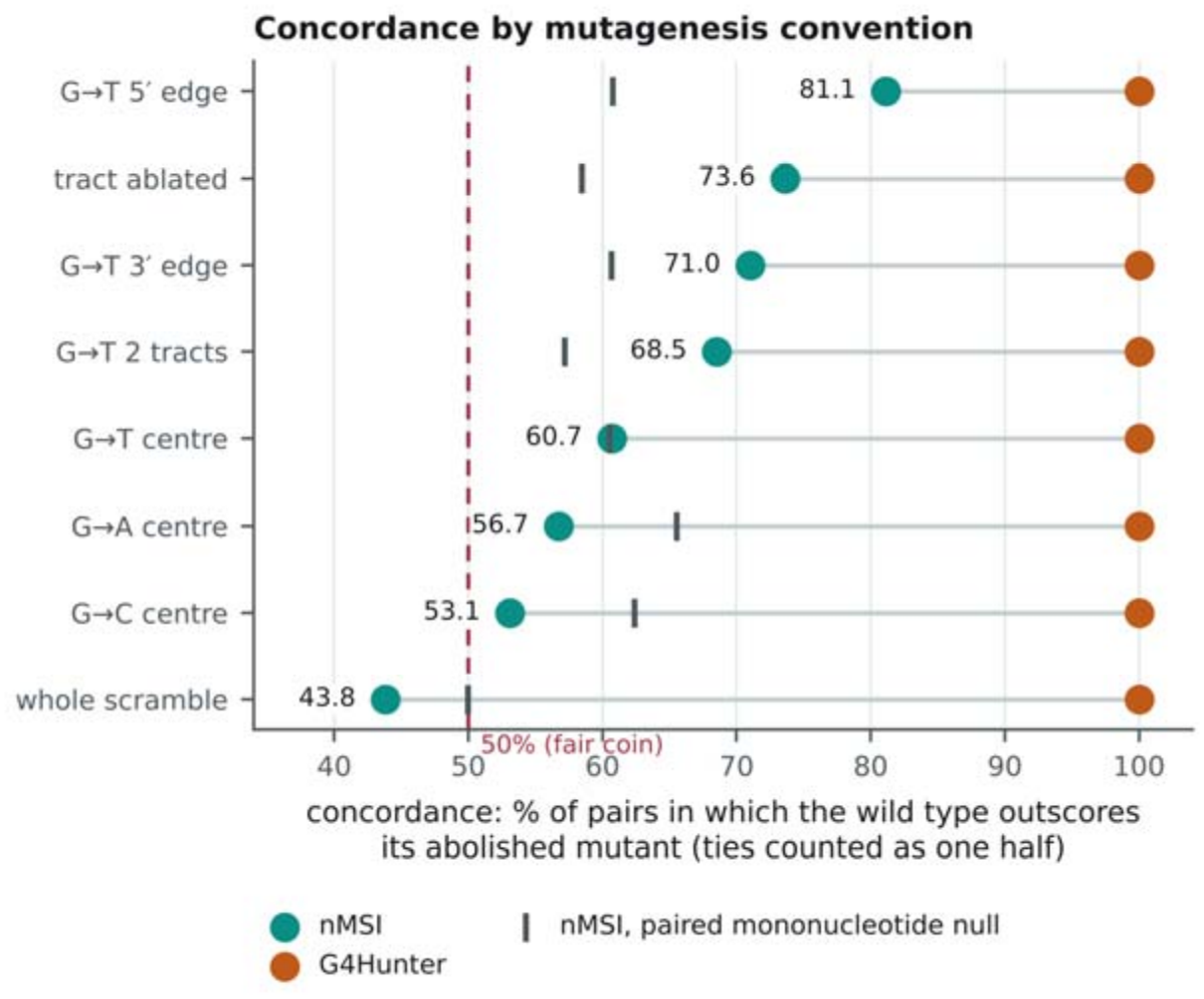
Concordance by mutagenesis convention. Percentage of verified pairs in which the wild type scores higher than its G-quadruplex-abolished mutant, for nMSI and for G4Hunter applied to the same pairs, with ties counted as one half. Vertical marks give the concordance expected for nMSI under the paired mononucleotide null, and the dashed line marks 50%. Tests against a null probability of one half and against the paired nulls are given in Supplementary Table S13.

Third, no paired null returns a stable verdict, and none can certify a positive control (Supplementary Table S13). Against a paired mononucleotide null, in which each wild type and its mutant are shuffled together, the G→T and G→A centre conventions ceased to be significant while both edge conventions remained so. Against the paired dinucleotide null the pattern inverted, partly because the wild types scored above 58.6% of their own dinucleotide shuffles but only 48.5% of mononucleotide shuffles. Applied to G4Hunter, which falls with every guanine substitution, both paired nulls returned p = 1.000, because the shuffled wild type keeps its extra guanines. The inversion largely recurred across all eligible A549 motifs. Under the paired mononucleotide null, both edge conventions were significant and the G→T and G→A centre conventions were not, although the G→C centre convention now was. Under the paired dinucleotide null, every centre convention was significant and neither edge convention was (Supplementary Table S14). A paired shuffle null thus tests whether a wild type outscores composition-matched rearrangements of the pair, rather than whether abolition is registered.

Fourth, once the substitutions are matched in placement, in the length of the tract hit, and in the bases flanking it, no score separates consensus-retaining from consensus-abolishing variants. Placing the same substitutions at other guanines and keeping variants that still satisfy the consensus confounds abolition with placement, because such variants hit loops and fewer tracts than a real mutant (Supplementary Tables S15 and S16). We applied the same substitution, at the same tract position and with the same new base, to every combination of one or two tracts of each consensus-positive wild type (Supplementary Table S17). Only wild types with surplus tracts have variants of both kinds, 88 to 270 of the 498 depending on the design (144 for single-tract centre substitutions, 128 of them from the A549 G-rich set). That matching leaves one systematic difference. Abolishing variants hit shorter tracts than retaining ones, because a substitution at the edge of a run of four or more guanines leaves a run of three and usually keeps the consensus. The mean length of the hit tracts was 3.0–3.4 against 3.9–4.0 nt for edge substitutions and 3.4–3.6 against 3.7–3.8 nt for centre substitutions (Supplementary Table S18). When tract length was not matched, G4Hunter appeared to rank edge variants inversely (mean q 0.31–0.34 on the pooled set and 0.34–0.35 on the 22,318 eligible A549 motifs). On the A549 motifs, nMSI appeared to rank retaining variants marginally above abolishing ones (0.51–0.54; Supplementary Tables S14 and S17). The G4Hunter inversion is an effect of tract length alone. When each abolishing variant is compared only with retaining variants whose hit tracts have the same lengths, G4Hunter scores the two classes identically under every design (q = 0.500), albeit necessarily, since G4Hunter depends only on run lengths. nMSI still departed from one half by up to about eight points, below one half for centre substitutions (0.47–0.50 on the A549 motifs, 0.45–0.49 on the pooled set) and above it for edge substitutions (0.53–0.57 and 0.52–0.58). That residual depends on the bases flanking the hit tracts, which determine whether the boundary words created by a substitution are scored or cancel. Matched on those flanks as well, q is exactly 0.500 for centre substitutions, again necessarily, as the same words are then changed. For edge substitutions on the A549 motifs, q was 0.48–0.50 (854 to 1,534 wild types). Only the two-tract 5′-edge design departed from one half, by under two points and in the inverse direction (0.482, 95% interval 0.467–0.497). On the few pooled wild types that admit the matching, the intervals were wide (0.38–0.47, 13 to 33 wild types; Supplementary Table S18). The following two conclusions can be made. First, when the folding label is a rule about runs and spacings, a score that separated the two kinds of variant would merely reproduce that rule, so such a design cannot show that a sequence score registers folding. Second, no sequence score separates the two classes beyond its response to the local sequence around the substitution, even in a selected, tract-rich subset in which many abolishing variants may still fold. The concordances above therefore measure the response of each score to the placement of the substitutions.

Of the parity indices, MSI responds most strongly to edge substitutions and spans a wider range than nMSI because the same unpartnered trinucleotide is injected into every tract (53.7% at the G→T centre to 94.3% at the 5′ edge; Supplementary Table S13). Matched on placement, on the length of the tract hit and on its flanking bases, MSI too ranks retaining and abolishing variants alike (q = 0.48–0.50 on the A549 motifs; Supplementary Table S18).

A complementary scan makes the same point without reference to any convention. Enumerating every single-base substitution at every position of every guanine tract of length three or more across the 538 sequences gave 25,452 mutations (Supplementary Table S19 and Supplementary Figure S3). Pooled over positions, 29.6% raised nMSI, 20.5% left it unchanged and 49.9% lowered it. Broken down by position, the proportion that lowered it was 55.5% at the 5′ edge, 43.1% in the tract interior and 54.3% at the 3′ edge. The direction in which a convention moves the index is largely set by the location in the tract it substitutes and by the base substituted (Supplementary Figure S3).

### The Index Reads the Number of Guanine-Tract Boundaries

The sequences may carry little order beyond their composition, or the order they carry may lie in the part of the count vector that the index discards. To find what separates real quadruplex sequence from its own shuffles, we first asked what a matched shuffle destroys. We counted guanine-tract words (GGG, counted without overlap) in the 98 consensus-negative reference sequences, the 102 of 298 that fail the Quadparser consensus less the four excluded sequences, against twenty matched shuffles of each.

The real sequences carried more GGG than their own shuffles (2.949 against 2.223, p = 7.0 × 10−6, Wilcoxon signed-rank; 2.564 in dinucleotide shuffles). They also carried fewer long runs, with about half as many five-guanine runs and fewer than a sixth as many seven-guanine runs as random rearrangement produced. Counted with a sliding window, as the index counts words, the GGG difference vanishes (4.02 against 3.92, p = 0.85), since the longer runs of the shuffles each contribute several overlapping GGG words. What distinguishes real sequence is how its guanines are grouped into runs, not how many GGG words the index sees. Runs of exactly three guanines are the most enriched in real quadruplex sequence, at 30.9% of all runs against 12.7% in matched shuffles, 2.4 times their share in shuffles (2.1 times per sequence). They are as common as single-guanine runs, which are strongly depleted (30.9% against 49.3%). The shuffled distribution is close to geometric, the form expected when a fixed number of guanines is placed at random (Figure 4A). This reflects the structural requirement, since a three-layer stack of guanine tetrads needs three consecutive guanines in each of four tracts. A single guanine cannot serve as a tract and runs much longer than four do not add anything to the stack while allowing the structure to fold in competing registers.

**Figure 4.**
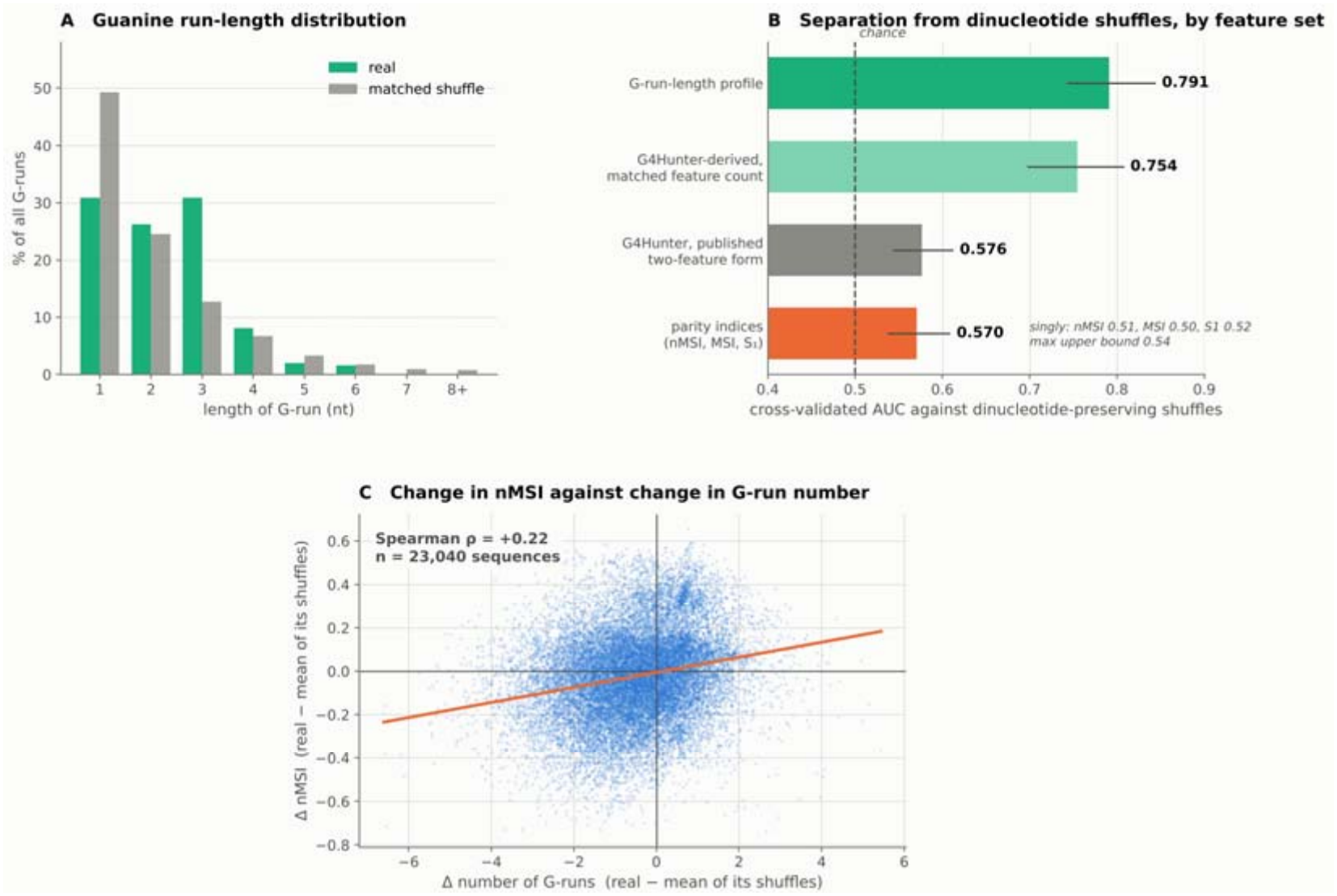
Guanine run lengths and the separation of quadruplex sequences from their shuffles. (A) Distribution of guanine run lengths in the 98 consensus-negative reference sequences and in length- and composition-matched shuffles of the same sequences. (B) Cross-validated AUC for separating the same 98 sequences from dinucleotide-preserving shuffles, by feature set, with folds grouped by source sequence; horizontal lines are 95% intervals, the dashed line marks chance (AUC 0.5), and the values for each parity index used alone are given beside the bars. (C) Change in nMSI against change in the number of guanine runs for each of the 23,040 A549 motifs, each expressed as the real value minus the mean over 100 mononucleotide shuffles of the same sequence; the line is a least-squares fit, and the Spearman correlation and number of sequences are given in the panel.

The classifier was provided the guanine run-length profile comprising the number of runs of each length scaled by sequence length, together with the longest run, the number of runs and the mean run length. It separated real from shuffled sequence at a cross-validated AUC of 0.791 against mononucleotide shuffles and 0.791 against dinucleotide shuffles, with folds grouped by source sequence (Figure 4B). On the same task, the parity measures sat between 0.50 and 0.52 when used singly against dinucleotide shuffles. Against mononucleotide shuffles, nMSI alone reached 0.47, a cross-validated value below one half that indicates no consistent direction. G4Hunter-derived features, matched in number, reached 0.754, whereas the published two-feature form of G4Hunter reached 0.576. A signal is present in these sequences, and the parity measures are unable to recover any of it. We did not test the run-length profile on non-quadruplex sequence, and part of this signal may be generic to real DNA.

We then split the trinucleotide counts into three sets: (i) the 24 signed pair differences; (ii) the non-self-reverse fraction, the normalised denominator of nMSI, which with the differences determines it; and (iii) the 16 self-reverse counts and 24 pair sums that its numerator discards. Each set was used in the classifier of Figure 4B (Supplementary Table S20). For the 538 wild types against dinucleotide shuffles, the signed differences reached AUC 0.542 (0.576 as absolute differences, closer to what the numerator sums), the denominator alone 0.609 and both together 0.619. The 24 pair sums reached 0.691 and the discarded counts together 0.748, matching all 64 word counts. For the 98 consensus-negative reference sequences the signed differences reached 0.566 and 0.528 against mononucleotide and dinucleotide shuffles and the discarded counts 0.732 and 0.633. Much of the separating information lies in what the numerator discards, and part of what nMSI carries comes through its denominator, the fraction of scored words. Chromosome 21 fragments matched to 528 of the 538 wild types in length and GC content and lacking any quadruplex motif showed the same ordering much more weakly (0.520 for the signed differences, 0.552 for the pair sums and 0.551 for the discarded counts). Thus, the magnitude of this signal is specific to quadruplex sequence, even if its location is partly generic.

The same experiments also suggest what the index can capture. A guanine run flanked by the same base on both sides, as in AGGGA, contributes boundary words AGG and GGA that are exact reverses and so cancel. In contrast, flanks that differ do not cancel. Across the A549 motifs 41.1% of runs carry identical flanks and boundary words contribute 35.4% of the numerator, so the cancellation is a special case. Empirically, the index rises with the number of runs. A real quadruplex sequence packs its guanines into few long runs, whereas a shuffle scatters them into many short ones. Across the 23,040 A549 motifs, real sequences carried 0.49 fewer guanine runs than their own shuffles, and the change in nMSI tracked the change in run number (Spearman ρ = +0.221, p = 2 × 10□²□²; Figure 4C).

On this class of sequence, the index does not rise with guanine-tract architecture. The 23,040 A549 motifs scored below their own composition-matched shuffles. Against mononucleotide shuffles the pooled AUC was 0.463 for nMSI (95% interval 0.460–0.466) and 0.419 for MSI (0.416–0.422), a real sequence outscoring only 46.1% and 40.1% of its own shuffles respectively, with ties counted as one half (paired Wilcoxon p = 4 × 10□□□ and p < 10□³□□). The 538 wild types of the mutagenesis experiment pointed the same way, though not significantly for nMSI, outscoring 48.5% of their own mononucleotide shuffles (p = 0.21; 43.6% for MSI, p = 1.0 × 10□□). Against dinucleotide-preserving shuffles nMSI sat slightly above chance (pooled AUC 0.529, 95% interval 0.527–0.531, Wilcoxon p < 10 ³□□), as did the 538 wild types (58.6%, as noted above). The first 300 motifs, all from chromosome 1, gave the same pattern more strongly against mononucleotide shuffles (AUC 0.43 and 0.39; Supplementary Table S21). The index separates real sequence from its shuffles only weakly, and in a direction that depends on the shuffle model, sitting below its mononucleotide shuffles and slightly above its dinucleotide shuffles.

### Four Effects Account for the Apparent Success of the Descriptor

A composition-independent structural correlate of quadruplex formation would be valuable, and the absence of any correlation with GC content could suggest that these descriptors provide one. Four separate effects produced that appearance.

#### Composition reproduces most of the correlation

Wild-type symmetry correlated with G4Hunter propensity across the reference set (Spearman ρ = +0.254 for nMSI and +0.333 for MSI, n = 294 of 298, the four sequences containing U or N being excluded) and across the A549 motifs (ρ = +0.232 for nMSI and +0.407 for MSI, n = 23,040). To ask how much of this composition alone produces, each sequence was replaced by a single shuffle of itself which destroys all quadruplex architecture while preserving length and base composition exactly (or, under dinucleotide shuffling, the dinucleotide composition), and its correlation with the wild-type G4Hunter score was averaged over 200 such draws. A single shuffle is the matched comparison, since the real index is itself a single value (Supplementary Table S22). For MSI, no association of substance remained once each sequence’s composition-expected value was held constant. The partial ρ was +0.06 and +0.09 in the reference set (p = 0.34 and 0.13) and −0.02 and +0.03 across the A549 motifs, nominally significant at that size but negligible. One shuffle reproduced 89% of the MSI correlation in the reference set (95% bootstrap interval 72–114%) and 98% (96–100%) across the A549 motifs under mononucleotide shuffling, and 94% and 96% under dinucleotide shuffling. Rescaled to the dispersion of the real index, these shares fell to 53% and 81% under mononucleotide shuffling and 89% and 94% under dinucleotide shuffling. For nMSI, composition reproduced 46% (16–72%) in the reference set and 57% (54–60%) across the A549 motifs under mononucleotide shuffling, and 76% (59–93%) and 71% (69–74%) under dinucleotide shuffling. The rescaling changed these shares little (38–75%). A weak association remained once the composition-expected value was held constant (partial ρ = +0.11 to +0.17; p = 0.005 and 0.02 in the reference set and below 10 in the A549 set). For MSI, then, the association with quadruplex propensity is carried by composition and length, and once composition is held constant no substantive residual remains. For nMSI, composition carries roughly two-fifths to three-quarters of it, and this analysis cannot connect the small residual dependence on arrangement with folding.

#### Composition may also account for the separation of experimentally labelled sequences

Each of the 5 non-forming sequences is a guanine-depleted mutant of one of the 17 forming ones. On these sequences nMSI separated the two classes at AUC 0.906 (95% interval 0.753– 1.000) and MSI at 0.941, and the criterion nMSI ≥ 0.50 classified them with 76.5% sensitivity and 100% specificity (77.8% on the 18 quadruplexes tested, among them a KRAS swap construct not reproduced here). The mean nMSI of each sequence’s own mononucleotide shuffles, which reflects composition alone, already reached 0.812, and the guanine fraction 0.976, the number of G≥3 tracts 0.982 and G4Hunter 0.988 (Supplementary Table S23). The set shows only that the indices’ performance on it is attainable from guanine content alone. The 0.50 criterion was suggested previously by inspecting data that include these sequences. At their lengths (18–49 nt), the length-matched baseline at uniform composition rises from 0.34 to 0.50. At their own compositions it reaches 0.50 for 16 of the 22 (Supplementary Table S11). The criterion therefore encodes length and composition as much as symmetry.

#### The controls employed were not composition-neutral

As established above, a fixed criterion encodes length and composition. It matters which compositional variable is held constant. Neither index correlated with GC content across the reference set (MSI, ρ = −0.020; nMSI, ρ = −0.095; both non-significant), and controlling for GC content left the symmetry-propensity correlation undiminished. This might be read as evidence that the indices are independent of composition. GC content is nevertheless not the relevant compositional axis for G-rich sequence. nMSI correlated with G-versus-C strand skew at ρ = +0.408 (p = 3.3 × 10−13), more strongly than with quadruplex propensity itself. Holding skew constant reduced the symmetry-propensity correlation by about 40%, from ρ = 0.254 to 0.153. Notably, strand skew is precisely the axis along which the overlap constant κ was found above to be least stable.

#### Wild-type-versus-mutant comparisons carry a mis-specified null

A sign test comparing a quadruplex with its abolished mutant assumes that the two are equally likely to score higher in the absence of any real effect. Nevertheless, because abolition removes guanine, the two are not equally likely. The 14 wild-type/mutant pairs, in which every mutant replaces two to twelve bases of its wild type, show this directly (Supplementary Table S1). We shuffled each wild type together with its mutant, so that every null pair kept the composition of the real pair and the number and kind of the substitutions. The null wild type then scored higher on MSI in 83.6% of draws on average, with ties counted as one half (77.6% under dinucleotide shuffling). Composition alone predicts that 11.7 of the 14 wild types score higher on MSI (10.9 under dinucleotide shuffling). The observed concordance of 12 of 14, which returns p = 0.0065 against a null probability of one half, is what composition alone predicts (one-sided exact tail p = 0.55, and 0.26 under dinucleotide shuffling). Even a perfect concordance could not have shown more, because with per-pair nulls this close to one even 14 of 14 would return only p = 0.06 under the mononucleotide null. For nMSI, whose nulls are lower, 11 of 14 against an expected 9.2 returns p = 0.19 and 0.071, the latter falling to 0.025 if every per-pair null were 0.05 lower than estimated (Supplementary Table S1). The five published wild-type/mutant pairs for which sequences are available (27,28) behave in the same way. Shuffling each member independently still gave the wild type the higher score in five of five, with P(shuffled wild type > shuffled mutant) averaging 0.653 for nMSI and 0.841 for MSI (Supplementary Table S24). Calibrated against their own shuffles, the wild types in those pairs sat close to expectation (mean z = +0.43) while the mutants sat well below it (mean z = −1.27). The explanation lies in the sequences themselves. Two of the published mutants are alternating dinucleotide repeats, (TG)_n_ and (GA)_n_, and TGT, GTG, GAG and AGA are all self-reverse, such that the index excludes the entire mutated tract and scores only the short flanks.

### Detection of Reading Frame in Annotated Coding Sequence

The reading frame is the opposite kind of feature within the same arithmetic. It imposes a repeating, directional constraint on which triplets occur while failing to provide substantive information about base composition. Unlike a guanine tract, moreover, the triplets it favours are mostly not their own reverses. It should be detected strongly, given enough sequence.

We used the annotated loci described in the Methods, in which each gene carries a CDS feature with exon coordinates. After requiring a whole number of codons, an ATG start, only ACGT characters and no premature stop codon, 1,076 coding sequences remained, spanning 40 to 5,522 codons with a median of 386.5. The negative set comprises the introns and untranslated flanks of the same loci, that is, 2,952 pieces of real genomic sequence drawn from the same neighbourhoods. This is a harder control than a shuffle, because it retains whatever local composition and repeat structure real DNA possesses and matches the positives for isochore context.

Separating real coding sequence from length-matched real non-coding sequence, the frame-resolved index improved steeply with open reading frame length, reaching AUC 0.718 at 60 to 100 codons, 0.850 at 100 to 150, 0.931 at 150 to 250, 0.967 at 400 to 800 and 0.984 at 800 codons or more, each the mean over 200 draws of length-matched non-coding windows (Figure 5A). The frame-free index computed on the same sequences was much weaker throughout, between 0.574 and 0.755. The direction was as predicted, with coding sequence showing greater imbalance between reverse pairs than non-coding sequence of the same length. The prediction is supported for long coding sequence.

**Figure 5.**
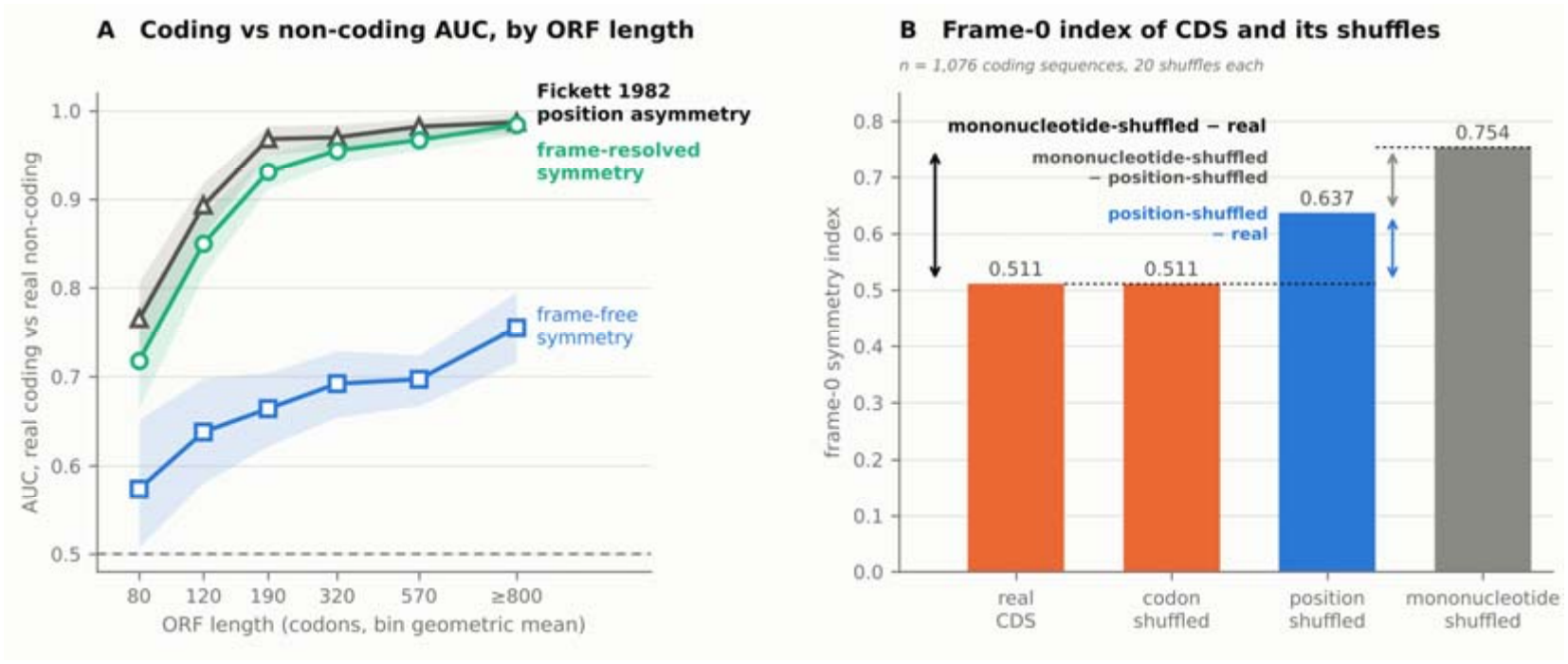
Mirror symmetry of coding and non-coding sequence from the same loci. (A) AUC for separating coding sequence from length-matched non-coding sequence of the same loci, by ORF length, for the frame-resolved index, the frame-free index and Fickett’s position-asymmetry statistic (30). Bins are labelled by the geometric mean of their limits, except the open top bin of 800 codons or more; points are means over 200 draws of length-matched non-coding windows and shaded bands the 2.5–97.5% range over draws, and the dashed line marks chance (AUC 0.5). (B) Mean frame-0 index over the 1,076 coding sequences (real CDS) and over three controls, each with 20 shuffles per sequence: whole codons shuffled (codon shuffled), bases shuffled within each codon position (position shuffled) and bases shuffled without regard to position (mononucleotide shuffled). Bars give the means and arrows the differences between them.

The same experiment establishes the limit of the finding. Fickett’s position-asymmetry statistic, published in 1982, matched or exceeded the index at every ORF length tested (0.765 against 0.718 at 60 to 100 codons, 0.987 against 0.984 at 800 codons or more) (30). It needs no annotated frame, because it is unchanged by a cyclic shift of the three codon positions. A hexamer log-likelihood ratio of the kind used in coding-potential tools (31), fitted within each training fold and scored out of fold, was far stronger than either (0.884 at 60 to 100 codons and 0.99 or more beyond 150). The index cannot, however, identify the frame that is read. Picking the lowest of the three frame values beat a random pick (one-sided binomial p = 3.1 × 10□□), but the frames are not exchangeable. The lowest value fell in the true frame in 40.0% of coding sequences, in the frame shifted by one base in 13.5% and in the frame shifted by two bases in 46.6%, so the rule picked the wrong frame more often than the right one. The true frame lay below the first shifted frame in 766 of 1,076 sequences but below the second in only 497 (two-sided sign test p = 0.013, in the opposite direction; mean nMSI 0.511, 0.565 and 0.506). By length the true frame was lowest in 33.9% to 46.0% of sequences, and the frame shifted by two beat it in three of the six bins. The discrimination in Figure 5A thus reflects a depression of symmetry shared by the true frame and the frame shifted by two, not a recognition of the frame.

### The Frame-Resolved Index is a Function of the Codon Count Table

Permuting whole codons within a sequence leaves the codon counts unchanged while destroying codon order. In the correct frame the index should depend solely upon the codon counts because in frame 0 the non-overlapping trinucleotides simply are the codons. On all 1,076 real coding sequences the largest difference produced by codon permutation was 0.00 (Figure 5B). The frame-resolved index in the correct frame is a codon-usage statistic, in that it depends on the table of how many times each codon occurs. The frame-resolved index carries no information whatsoever about the order in which the codons appear.

This identity accounts for all three observations reported above. It explains the detection, because codon usage is strongly biased (34,35) and, as shown in Figure 5B, that bias runs in a definite direction with respect to reversal. It is consistent with the index doing no better than Fickett’s statistic in practice, since both respond to the same codon bias, measured in different ways. It also indicates which is the better estimator, because position within a codon is a meaningful quantity whereas reversing a codon has no biological relevance. Finally, it accounts for the failure to locate the frame. The triplets of the frame shifted by two bases contain the first two positions of every codon, and inherit their bias almost entirely, whereas those of the frame shifted by one contain the first two positions only split across adjacent codons and are depressed far less.

Of the three controls in Figure 5B, shuffling bases within each codon position, which preserves the per-position base composition that Fickett’s statistic reads while destroying codon identity, recovered 52% of the depression relative to mononucleotide-shuffled sequence (95% bootstrap interval 50–53%; 71% relative to length-matched non-coding windows). The remaining 48% is reproduced by per-position base composition alone. Roughly half of the depression of the index arises from codon identity, which Fickett’s statistic does not read. In practice, however, the two are not complementary. On 660 randomly drawn coding sequences and 660 length-matched non-coding windows Fickett’s statistic and the frame-0 index correlated at ρ = −0.799 (pooled across the two classes, so that the correlation partly reflects the separation between them). In cross-validated logistic models (folds stratified by class but not grouped by locus), Fickett alone reached AUC 0.962, the symmetry features (frame-0 and frame-free indices) alone 0.914, and the two together 0.965, a gain of 0.003 against a fold-to-fold standard deviation of that gain of 0.006. On all 1,076 sequences the gain was 0.001.

### Detection at the Lengths of Quadruplex Motifs

Quadruplex motifs are a few tens of nucleotides long and open reading frames hundreds of codons. Because the baseline itself rises with length, the contrast between the weak quadruplex results and the strong coding result could be one of length rather than of word structure. Three comparisons at matched length suggest that length accounts for much of it. First, coding sequence cut to quadruplex lengths is detected only weakly. In-frame fragments of 8 to 20 codons (24–60 nt) were separated from length-matched non-coding windows of the same loci at AUC 0.533–0.611 by the frame-resolved index and 0.534–0.543 by the frame-free index, rising to 0.762 and 0.593 at 60 codons. Fickett’s statistic reached 0.687–0.765 at 24–60 nt (Supplementary Table S25), so the weakness at short length is partly specific to the index.

Second, in random sequence of 25, 40 and 60 nt, a planted mirror repeat, a random segment of one quarter of the length followed by its reverse, was separated from the same segment followed by a permutation of itself at AUC 0.82, 0.87 and 0.88 at uniform composition and 0.78, 0.84 and 0.87 at G-rich composition. A mirror repeat supplies the reverse partner of every word in its segment and is close to the most favourable case for the index. Four planted GGG tracts, compared with a uniform permutation of the same sequence, were registered weakly and inversely, at AUC 0.42–0.46, against 0.61–0.74 for G4Hunter (Supplementary Table S26). Third, in unannotated human sequence, 300-nt windows of chromosome 21 containing a quadruplex motif and windows without one, matched on GC content, were barely separated by nMSI (AUC 0.528 for the permissive motif and 0.538 for the consensus), whereas |G4Hunter| separated them at 0.613 and 0.719 (Supplementary Table S4). At matched length, the index registers coding fragments, planted guanine tracts and quadruplex-containing windows at similarly weak levels, and these data do not show that the kernel, rather than length, explains why the reading frame of long coding sequence is detected strongly, and quadruplex sequence is not.

### Behaviour on Human Chromosomal Sequence and the Source of the Departure

Everything above rests upon a background model in which bases are drawn independently, whereas real genomic DNA carries repeats, CpG islands, isochore-scale drift and the imprint of biased gene conversion (36,37). On 700 random windows of clean chromosome 21 sequence at each of six lengths from 60 to 3,000 nucleotides, each compared with the prediction for its own length and composition, real DNA is consistently less mirror-symmetric than predicted.

At three kilobases it falls 0.161 below the prediction, more than eleven standard deviations of the baseline (Table 4, Figure 6A). Windows are not independent, so nominal significance here is informative. The composition dependence of κ does not account for the discrepancy, moving the baseline by at most 0.006 at 300 nucleotides over the 5th to 95th percentile range of GC in these windows (0.28 to 0.58). Nor do repeats account for it. With every soft-masked base excluded, mean z is −1.79 and −6.78 at 300 and 1,200 nucleotides (Supplementary Table S3). At 3,000 nucleotides only 187 heavily overlapping windows remain that are insufficient for interpretation. For fixed pair totals, unequal probabilities of a word and its reverse can only raise the expected imbalance. Non-reversibility also changes the pair totals and the dependence between words, so its net direction is an empirical matter. Under a reversible background a word and its reverse remain equally likely, so any part of the deficit that comes from their being unequally likely must come from non-reversibility. Vertebrate DNA carries a conspicuous violation of this kind, in that CpG is depleted through deamination of methylated cytosine (38) whereas GpC is not. Six of the eight CpG-containing trinucleotides have a reverse containing GpC (CGC and GCG are self-reverse), so CpG depletion feeds into the numerator. Across all 133,601 windows the deficit correlated with GC content at ρ = +0.409 and with CpG under-representation at +0.157, and holding GC constant the CpG term predicted it more strongly, at partial ρ = +0.322 (Figure 6B; +0.428 in repeat-free sequence, Supplementary Table S3).

**Table 4.**
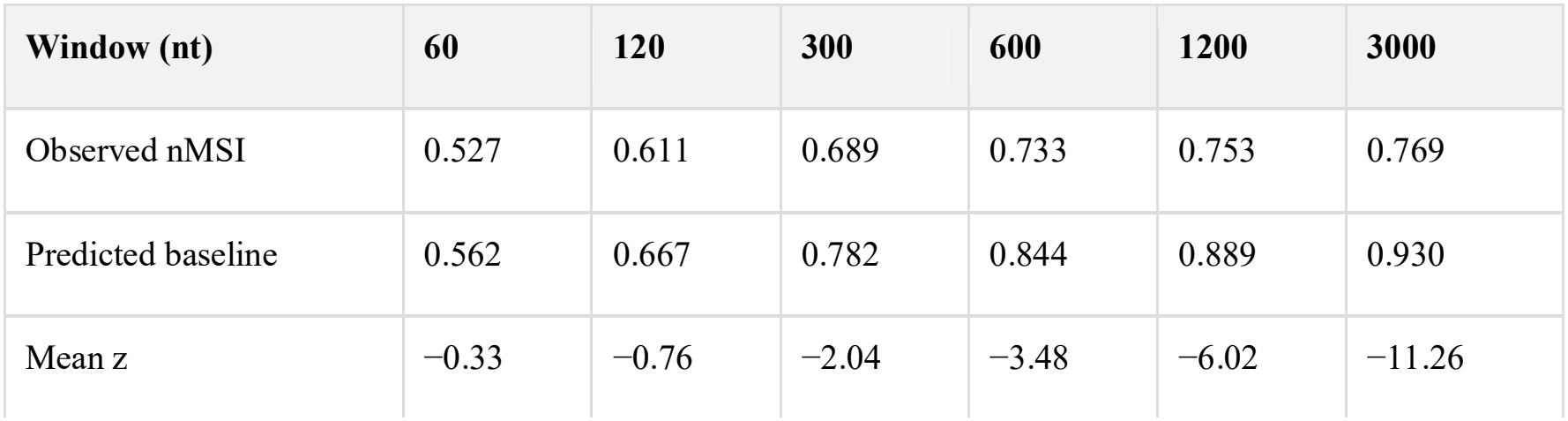
Observed and predicted nMSI on 700 random windows of clean human chromosome 21 sequence per window length.

| **Window (nt)** | **60** | **120** | **300** | **600** | **1200** | **3000** |
|---|---|---|---|---|---|---|
| Observed nMSI | 0.527 | 0.611 | 0.689 | 0.733 | 0.753 | 0.769 |
| Predicted baseline | 0.562 | 0.667 | 0.782 | 0.844 | 0.889 | 0.930 |
| Mean z | −0.33 | −0.76 | −2.04 | −3.48 | −6.02 | −11.26 |

**Figure 6.**
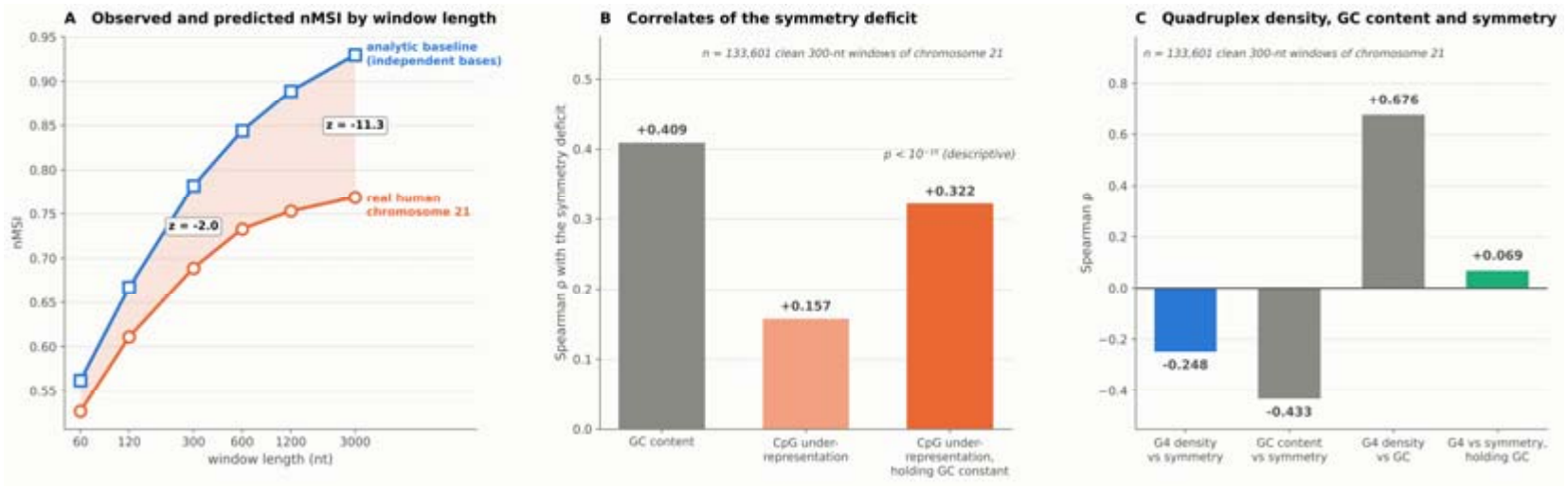
Mirror symmetry of human chromosome 21 sequence. (A) Observed nMSI on 700 random windows of clean chromosome 21 sequence per window length, and the analytic baseline for each window’s own length and composition (values as in Table 4); the shading marks the difference, and the labels give the mean z at 300 and 3,000 nt. (B) Spearman correlation of the symmetry deficit with GC content and with CpG under-representation across all 133,601 clean 300-nt windows, and the partial correlation with CpG under-representation holding GC content constant; p-values are descriptive, since neighbouring windows are not independent. (C) Spearman correlations of quadruplex density with mirror symmetry and with GC content, of GC content with mirror symmetry, and the partial correlation of quadruplex density with mirror symmetry holding GC content constant, across the same windows (values as in Table 5).

**Table 5.** Quadruplex content and mirror symmetry in clean 300-nt windows of human chromosome 21, with and without GC content held constant (n = 133,601 windows). p-values are descriptive, since neighbouring windows are not independent.

| **Relationship** | **Spearman ρ** | **p** |
|---|---|---|
| G4 density versus mirror symmetry | −0.248 | < 10□<sup>1</sup>□ |
| GC content versus mirror symmetry | −0.433 | < 10□<sup>1</sup>□ |
| G4 density versus GC content | +0.676 | < 10□<sup>1</sup>□ |
| G4 density versus mirror symmetry, holding GC constant | +0.069 | < 10□<sup>1</sup>□ |

A direct decomposition measures the components (Supplementary Table S5). Within GC bins of 0.02 we simulated windows from an independent-base model, from a reversible first-order chain fitted to the symmetrised dinucleotide counts and from an unconstrained first-order chain fitted to the observed counts, so that the differences between their mean nMSI split the deficit exactly. Of a mean deficit of 0.093 relative to independent bases, reversible first-order memory accounted for −0.002 (−2%), first-order non-reversibility for 0.074 (80%), and the residual beyond a bin-pooled first-order chain, which includes higher-order structure and between-window variation at fixed GC, for 0.020 (22%). How much of the non-reversible part is due to CpG/GpC asymmetry depends on the order of attribution. Removing that asymmetry from the fitted chain accounts for 60% of the deficit and adding it alone to the reversible chain for 35%. The departure of human sequence from the parity baseline is therefore mostly first-order non-reversibility, of which CpG/GpC asymmetry is a large part. Repeating the decomposition on chromosome 22, which is GC-richer (G+C 0.47 against 0.41) and denser in CpG islands, gave the same ordering and nearly the same shares, first-order non-reversibility accounting for 84% of a larger mean deficit of 0.117 and CpG/GpC asymmetry for 62% of it.

The departure is in part a readout of how far a genome lies from a reversible background, and it indicates a route to a genomic null. The biased-coin model (Supplementary Methods S10) supplies the non-reversible part, although the effective number of words and the spread would have to be fitted, as the sliding-window correction is. A per-window null of this kind, and its application to CpG deamination in human DNA are currently being pursued by us.

### Quadruplex Content and Mirror Symmetry in Unannotated Human Sequence

Across the same 133,601 windows, 48% of which contain the permissive quadruplex motif of four G≥2 tracts, windows containing a motif had lower mirror symmetry than those that did not (0.6716 against 0.7079), and quadruplex density and symmetry correlated at ρ = −0.248 (p < 10^−15^). Holding GC content constant removed the negative association and left a weak residual of the opposite sign, a partial correlation of +0.069 (Table 5, Figure 6C). With this many windows it is nominally significant, but it is less than a third of the raw association in magnitude and points away from it. Quadruplex-containing windows are GC-rich, and GC-rich real sequence has depressed mirror symmetry. The small positive residual was much smaller in repeat-free sequence, where the raw association was −0.376 and the partial correlation holding GC content constant was +0.023 (Supplementary Table S3). These windows also differ from the full set in GC and motif content, so they do not by themselves attribute the residual to repeats.

The second row of Table 5 may be the most portable result in this work. In real human sequence mirror symmetry tracks GC content at ρ = −0.433, in a measure whose expected signed asymmetry is exactly zero at every composition. Part of this is expected even under the model, because the predicted baseline itself falls with GC content across these windows. The ρ is −0.74 between prediction and GC, although the predicted value falls by only about 0.006 across the 5th to 95th percentile range of GC, against about 0.10 observed. The departure from that prediction, which the model does not allow for, also rises with GC content (ρ = +0.409, Figure 6B). The proof holds under a model that draws bases independently and identically, and GC-rich real sequence is emphatically not that. Freedom from composition is accordingly a property of the measure under a model, and not a property of the measure in a genome.

### What the Index Can and Cannot Show

Across the four kinds of evidence examined, composition and length were the main supporters of the indices as quadruplex descriptors, though not by the mechanism first expected. We had expected the kernel of the numerator to explain why the index registers reading frame and not guanine-tract architecture. At matched length it registers both weakly, planted guanine tracts inversely. The information separating quadruplex sequence from its shuffles lies largely in what the numerator discards. Wild-type-versus-mutant comparisons proved to measure the placement of substitutions and the local sequence around them, not abolition, for the parity indices, and the length of the tract hit for G4Hunter.

A mirror-parity measure is a statement about the order of bases in which composition contributes no expected asymmetry. That is exact, since a word and its reverse are the same letters rearranged and no process that places bases independently and identically, nor any stationary reversible first-order process, can make one more likely than the other. The subtraction comes at a cost visible in the arithmetic. What survives in the numerator is the imbalance between a word and its reverse summed over pairs, and everything else is discarded from it, including how the self-reverse words are distributed among themselves. They affect the index only by displacing scored words.

For the G-quadruplex, this arithmetic is visible at the level of a single base. A substitution at the centre of a guanine tract produces a self-reverse word, which the index excludes. The boundary words decide whether the index moves. Centre substitutions leave the index unchanged far more often than the same substitutions placed at random (18–29% against 5– 8% in the pooled set, 9–16% across all A549 motifs), producing a spread across conventions of 28 and 30 points that is a property of the index. With run-based folding labels, abolishing and retaining variants matched in placement differ only in which tracts were hit, and hence in the lengths of the tracts hit. Once those are matched as well, G4Hunter scores the two identically, necessarily so, and the parity indices differ by up to about eight points, a residual that disappears when the bases flanking the hit tracts are matched too, even on 22,318 eligible A549 motifs. A wild-type-versus-mutant concordance therefore cannot validate a sequence descriptor of folding unless folding is measured independently of the sequence rule that defines it. On the only experimentally labelled sequences available here, the indices’ performance is attainable from guanine content alone.

The reading frame presents the opposite case within the same arithmetic. A codon is generally not its own reverse, and codon usage is strongly and consistently biased, such that a coding sequence produces exactly the class of between-partner imbalance that a parity measure is built to detect. In long coding sequence the measure reads it strongly, and the codon-permutation result explains why it does no better than statistics designed for the task. In the correct frame it depends only upon the codon counts and is a codon-usage statistic.

The kernel argument remains exact as a statement about the numerator. A feature carried by the distribution of self-reverse words, GGG among them, cannot register there. But the index is not blind to such features, since they displace scored words from the denominator, and whether a feature outside the kernel is detected depends on how much sequence is available and how concentrated the feature is. A planted mirror repeat is registered at 25 nt (AUC 0.82), a reading frame at the same length only weakly. The kernel thus marks what the numerator cannot register, not what the index as a whole will detect.

### Scope of the Closed Form Across the Parity Family

The baseline is tractable because a word and its exact reverse are equally likely under any independent-base model, so their combined count divides between them with probability one half. The closed form replaces per-sequence shuffling wherever words are counted without overlap. For sliding windows, it needs the composition-dependent constant κ, derived in its large-N limit and fitted for short sequences. It converts a fixed cut-off into something that can be checked and indicates how much sequence a word length requires. At uniform composition and a reference level of 0.50, these are 51, 221 and 1,057 nucleotides at word lengths three, four and five.

Where a paired comparison is made between sequences that differ in base composition, as any wild-type-versus-mutant comparison does, the per-pair null probability is not one half. The 12 of 14 concordance reported for MSI is an example. Composition alone predicts 11.7 of 14, and against nulls this close to one even 14 of 14 would not have been significant under the mononucleotide null. A null built from each pair, by shuffling the aligned wild type and mutant together, corrects the composition but does not test whether abolition is registered. It returns p = 1 for G4Hunter, which falls with every abolition. Testing registration requires variants matched in placement, in the length of the tract hit and in its flanks that differ in folding, and a folding label independent of the descriptor.

### Model Invariance, Genomic Behaviour and a Checklist for Deployment

The dependence of mirror symmetry on GC content in real sequence arises because GC-rich real sequence carries memory of exactly the kind that the independent-base model excludes. Under any stationary reversible first-order background a word and its reverse remain equally likely. By fitting successively richer first-order backgrounds, the deficit can be divided into three parts. The first is what reversible first-order memory produces, which can move the index either way. The second is what first-order non-reversibility adds, which includes unequal probabilities of words and their reverses together with its other effects on the word distribution. The third is a residual beyond first order. On chromosome 21 the first accounts for only a small part of the deficit (−2%), the second for 80% and the residual for 22%, and CpG/GpC asymmetry accounts for between 35% and 60% of the whole deficit depending on the order of attribution (Supplementary Table S5). The departure of real DNA from the parity baseline is thus a measurable property of genome composition history as well as an obstacle.

These findings suggest a short checklist for anyone deploying a measure from this family of descriptors: (i) derive the baseline in closed form where words are counted without overlap, and check it against shuffles for short or extreme-composition sequences, where the null departs from normality; (ii) check the minimum usable length for the chosen word size, at a stated reference level, before adopting it; (iii) ask whether the feature being sought is carried by self-reverse words or by imbalances between distinct paired words, which indicates in advance whether the numerator can register it at all; (iv) where the comparison is paired and the members differ in composition, measure the per-pair null rather than assuming it, and do not treat a wild-type-versus-mutant concordance as evidence that a descriptor registers folding unless placement, tract length and flanking bases are matched and folding is measured independently of the descriptor; (v) measure the correlation between the descriptor and base composition on the actual data before relying upon the independence; and (vi) compare the detection of different features at matched sequence lengths.

### Implications for the Annotation of Quadruplexes and Non-Coding Transcripts

Three consequences bear directly upon annotation practice. The first is that mirror symmetry should not be used to nominate non-canonical quadruplexes prospectively. A criterion that passes composition-matched shuffles as readily as real sequences will, applied across a transcriptome, return a candidate list whose size is set by sequence length and base composition and whose contents carry no structural warrant.

Second, the signal that the parity measures miss is substantial, at approximately 0.79 for the guanine run-length profile under either shuffle model and 0.75 for G4Hunter-derived features given the same number of features, against 0.50–0.52 for the parity indices singly. How guanines are gathered into tracts, as opposed to how many there are, may be under-used in annotation.

The third concerns experimental design rather than computation and follows directly from the mutagenesis experiment. Where a study reports that a sequence descriptor distinguishes a wild-type quadruplex from an abolished mutant, the position of the disrupting substitution within the guanine tract is part of the method and should be reported. A scrambled or repeat-forming control is a particularly poor choice, since alternating dinucleotide repeats consist entirely of self-reverse trinucleotides and are excluded from the index altogether.

### The Provenance of the Descriptors

The S_1_ symmetry index from which the mirror indices were adapted is due to Baisnée, Hampson and Baldi (4). The use of exact-reverse triplet asymmetry to separate coding from non-coding sequence is likewise not new, in that Nikolaou and Almirantis defined a codon asymmetry measure over mutually symmetric triplets and reported approximately 97% discrimination (20). The reading-frame results presented here are accordingly best read as confirming that finding on independent data, with length-matched negatives and against Fickett’s statistic and a hexamer model, and the codon-permutation identity as explaining why it works and where its limit lies. Afreixo and colleagues have developed the closest existing programme on symmetry beyond an independent-nucleotide expectation, under reverse-complement pairing and comparing observed with expected word counts rather than deriving the expectation of a ratio-form index (22–24).

The MSI and nMSI descriptors were introduced in our earlier preprint (21) and provides the worked case for the analysis presented here. The evidence offered there – a sign test against one half, a threshold chosen by inspecting the evaluation data, and an association with quadruplex propensity suggested on six promoter sequences – exemplifies the three pitfalls identified above and each of which is quantified here at scale.

## Limitations of the Present Study

Several limitations should be clearly highlighted. The finite-length part of the overlap constant κ is fitted (its large-N limit κ∞ is derived), and a single constant becomes a poorer description as the word lengthens. No correction for multiple testing was applied to the many tests reported, most of which are extreme, and those near conventional thresholds are identified as fragile (Supplementary Table S10). The spread of the baseline is modelled as a 1/√*N* scaling estimated from simulation rather than obtained in closed form.

The mutagenesis reported here is in silico, with declared conventions rather than the mutants of individual studies. Its value lies in the contrast between conventions. The folding labels are the Quadparser consensus, a run-based definition that fails 102 of the 298 G4-positive reference sequences. A sequence score that separated the matched variants would merely reproduce that rule, so an independent folding label at scale, such as G4-seq or G4 ChIP-seq signal at matched motifs, would be needed to show whether any sequence score registers folding. The matched comparison on the pooled set rests mainly on A549 sequences, and its repetition on all eligible A549 motifs gives the same result (Supplementary Tables S14 and S18). The comparisons of quadruplex and coding sequence also differ in organism, in the control and in the kind of test.

The pooled mutagenesis experiment draws its A549 members from the first 300 motifs of the peak table, all on chromosome 1. Its repetition on every eligible A549 motif changes the size of the tie rate and of the spread and narrows the placement-matched intervals enough to expose the difference in tract length between abolishing and retaining variants and the dependence of the remaining shift on the flanking bases, but leaves its conclusions unchanged (Supplementary Tables S14 and S18). The only experimentally labelled sequences are the 22 whose non-forming members are all guanine-depleted mutants. A pilot repetition on the GC-richer chromosome 22 left the decomposition unchanged but the chromosome 21 analyses should still be extended across the GC range and stratified by repeat annotation. Notably, chromosome 21 is small, gene-poor and atypical in repeat content while the claims are stated for human sequence generally. The coding analyses should likewise be replicated on human CDS, since the annotated loci employed here are from *Drosophila melanogaster*, whose codon bias is strong, and the comparison against Fickett’s statistic and the hexamer model may not transfer.

## Conclusion

A ratio-form parity index has an expected signed asymmetry of exactly zero at every base composition when bases are independent and identically distributed. We have derived the expectation of nMSI in closed form, as a ratio of expectations accurate to order 1/N and as an exact finite sum for non-overlapping counts, with a composition-dependent constant for sliding windows whose large-N limit is also derived. The baseline rises as 1 − C/√N, so a fixed cut-off such as nMSI ≥ 0.50 encodes sequence length, and on G-rich sequence composition, as much as symmetry. The numerator is blind to self-reverse words, GGG among them, which reach the index only by displacing scored words from its denominator. We developed these results through the mirror symmetry indices MSI and nMSI, which were proposed as candidate quadruplex descriptors (21). Their association with quadruplex propensity is reproduced by composition. For MSI once composition is held constant no substantive outcomes are obtained, and for nMSI composition reproduces roughly two-fifths to three-quarters. The separation of experimentally confirmed from non-forming sequences is attainable from guanine content alone. Wild-type-versus-mutant concordance spans 28–30 percentage points for nMSI, and more for MSI, across mutagenesis conventions, and it depends on the null. Once placement, the length of the tract hit and its flanking bases are matched, neither nMSI nor G4Hunter separates consensus-retaining from consensus-abolishing variants. The 12-of-14 wild-type/mutant concordance reported in the preprint is what composition alone predicts (11.7 of 14). The index separates long coding from non-coding sequence strongly, where it is a codon-usage statistic. At quadruplex lengths it registers coding sequence only weakly, and planted guanine tracts weakly and inversely. In human sequence its departure from the closed form is dominated by first-order non-reversibility. We recommend that mirror symmetry not be used to nominate quadruplexes, that baselines be computed for the length and composition at hand, and that wild-type-versus-mutant concordances not be taken as evidence of folding unless placement, tract length and flanks are matched and folding is measured independently.

## Data Availability

All analysis code, the mutagenesis pipeline and the per-pair output tables generated during the present study are available at https://github.com/bdatta-codes/parity-kernel, with an archived release deposited at Zenodo under DOI 10.5281/zenodo.24099675. The G4Hunter reference set, the A549 G4P-ChIP-seq peak collection and the human chromosome 21 assembly analysed here are available from their original sources as cited.

## Supplementary Data

Supplementary Data are available at NARGAB Online.

## Author Contributions

A.A.: Conceptualization, Methodology, Software, Formal analysis, Investigation, Data curation, Visualization, Writing – original draft. H.P.: Methodology, Software, Formal analysis, Validation, Investigation, Writing – review & editing. B.D.: Conceptualization, Methodology, Validation, Visualization, Supervision, Project administration, Funding acquisition, Writing – original draft, Writing – review & editing. All authors read and approved the final manuscript.

## Acknowledgements

Not applicable.

