## Supplementary Information for "A Closed-Form Expectation for Intra-Strand Parity Indices and the Limits of Their Use as G-Quadruplex Descriptors"

* Corresponding author. E-mail: bdatta@iitgn.ac.in

**Contents**

Supplementary Methods S1–S11

Supplementary Table S1. The fourteen wild-type/mutant pairs of main-text ref. 21 against their own paired nulls.

Supplementary Table S2. Composition of the three sequence collections.

Supplementary Table S3. Chromosome 21 analyses with repeats excluded.

Supplementary Table S4. Chromosome 21 windows with and without a quadruplex motif, matched on GC content.

Supplementary Table S5. Decomposition of the chromosome 21 symmetry deficit.

Supplementary Table S6. Validation of every computational component used in this study.

Supplementary Table S7. Parity indices across word length and pairing.

Supplementary Table S8. Verification of quadruplex abolition, by convention.

Supplementary Table S9. Mutagenesis results on consensus-positive wild types.

Supplementary Table S10. Sensitivity of the exact tails to error in the per-pair nulls.

Supplementary Table S11. Composition-matched baselines of the experimentally labelled sequences.

Supplementary Table S12. The fourteen oncogene-promoter quadruplexes against iid, analytic and empirical baselines.

Supplementary Table S13. Complete mutagenesis results: eight conventions × four measures.

Supplementary Table S14. Mutagenesis and placement-matched test on every eligible A549 motif.

Supplementary Table S15. Unmatched placement test.

Supplementary Table S16. Variants of the unmatched placement test.

Supplementary Table S17. Placement-matched comparison of consensus-abolishing and consensus-retaining variants.

Supplementary Table S18. Placement-matched test matched also on the length and flanks of the tract hit.

Supplementary Table S19. Complete single-substitution scan, by position and substituted base.

Supplementary Table S20. Separation of real sequence from its shuffles by trinucleotide-count feature set.

Supplementary Table S21. The A549 analyses on every guanine-strand motif.

Supplementary Table S22. Correlation of each index with G4Hunter, for the real index and single shuffles.

Supplementary Table S23. MSI, nMSI, G4Hunter and composition against experimentally labelled folding.

Supplementary Table S24. The five published wild-type/mutant pairs and their measured nulls.

Supplementary Table S25. Coding sequence cut to quadruplex lengths.

Supplementary Table S26. Planted paired-word and guanine-tract features.

Supplementary Figure S1. Empirical null distributions of the fourteen promoter quadruplexes.

Supplementary Figure S2. Distribution of the change in nMSI upon verified quadruplex abolition.

Supplementary Figure S3. Complete single-substitution scan of every guanine tract.

### Supplementary Methods

**S1. Genome-wide A549 motif set**

The A549 peak table (the 43,752 peaks with at least fivefold enrichment, hg19) lists in each peak every canonical motif of four or more guanine tracts (G≥3) separated by loops of at most seven nucleotides, on either strand. Taking every guanine-strand motif in table order gives 23,045 sequences of 15–85 nt from 14,005 peaks on all 24 chromosomes, 22,670 of them distinct. The script src/derive_a549_set.py rebuilds the set from the table. Its first 300 entries, all from chromosome 1, are the A549 G-rich set of the pooled experiment. Five motifs are a single uninterrupted guanine run (15–18 nt) and have no defined nMSI, because every trinucleotide in them is self-reverse. These were set aside, leaving 23,040.

The boundary-word, run-number, shuffle and composition analyses were repeated on these 23,040 motifs using the definitions, shuffle models and shuffle counts of the main analysis. The run-number and real-versus-shuffle analyses used 100 mononucleotide and 100 dinucleotide shuffles per sequence. The composition analysis used the mean of 1,000 mononucleotide and of 200 dinucleotide shuffles, with 95% intervals from 200 resamples of sequences (Supplementary Table S21). The mutagenesis experiment was repeated on the 22,318 motifs that meet its eligibility rule (ACGT only, at least 16 nt, at least four maximal G≥3 runs; where annotated tracts abut they form fewer maximal runs), all of which satisfy the Quadparser consensus. The eight conventions, the verification step and both paired nulls were unchanged, except that each pair received 200 mononucleotide and 100 dinucleotide paired draws in place of 1,000 and 400. The placement-matched test was repeated on the same motifs (Supplementary Table S14). The scripts are src/a549_full_set.py and src/a549_full_mutagenesis.py.

**S2. The pairs of ref. 21 and the composition share**

The fourteen promoter quadruplexes that had been previously studied (Arya, A. and Datta, B. (2026) *bioRxiv*, doi:10.64898/2026.07.05.736592) were compared with the G4-abolished mutants of the same length carrying two to twelve substitutions (data/ref21_wt_mutant_pairs.tsv, from Table 6 of that work). For each pair, MSI and nMSI of both members and the paired nulls of Supplementary Methods S8 were computed, with 2,000 mononucleotide and 1,000 dinucleotide joint shuffles (seeds 20261027 and 20261028). The observed concordance was referred to the exact three-outcome tail (Supplementary Table S1; src/ref21_pairs.py).

To measure how much of the correlation between an index and G4Hunter composition reproduces, each sequence was replaced by one shuffle of itself and the Spearman correlation of the shuffled index with the wild-type G4Hunter score was averaged over 200 replicate draws. The partial correlation of the real index with G4Hunter given its composition-expected value (the mean over the sequence’s own shuffles, with 1,000 mononucleotide and 200 dinucleotide draws for nMSI and 200 and 100 for MSI) is also reported. The share carries a 95% bootstrap interval from 200 resamples of sequences, each with 20 of its replicate shuffles (seed 20261130). The share was also recomputed after rescaling each shuffle’s deviation from its sequence’s shuffle mean to the dispersion of the real index about that mean (seed 20261031; Supplementary Table S22; src/composition_share.py).

**S3. Experimentally labelled sequences**

The evaluation set of the preprint that introduced MSI and nMSI comprises 18 quadruplexes whose folding was established by CD, NMR or G4-ChIP-qPCR, together with five non-forming sequences. The quadruplexes are the fourteen promoter quadruplexes, MYC WT, the KRAS swap construct of Esain-Garcia et al. (main-text ref. 27), and the GPX4 and CLIC4 quadruplexes of Chen et al. (main-text ref. 28). The non-forming sequences are MYC MUT, MYC MUT CORE and MYC MUT MIN (by CD) and mutGPX4 and mutCLIC4 (by G4-ChIP). The KRAS swap construct is not reproduced here, leaving 17 folding and 5 non-forming sequences (data/promoter_panel.fasta and data/published_pairs.fasta). For each sequence MSI, nMSI, the nMSI z-score against 2,000 mononucleotide shuffles of itself, the mean nMSI of those shuffles, G4Hunter, the Quadparser consensus, the guanine fraction and the number of G≥3 tracts were computed. Each was used as a classifier of folding, with a 2,000-resample bootstrap stratified by class (seed 20261119; Supplementary Table S23; src/experimental_labels.py).

**S4. Reference implementation and validation**

Every quantity reported in the main text is produced by a single reference implementation of MSI and nMSI, transcribed from the function used in the preprint that introduced the indices. Before any analysis was performed, it was verified against values computed with that function and stored before this study (deposited with the code). The validation cases and their outcomes are listed in Supplementary Table S6. The two consensus callers used as positive controls, G4Hunter and the Quadparser consensus, were reimplemented from their published definitions rather than obtained as binaries.

**S5. Exact expectation for non-overlapping counts**

For *N* words drawn independently, the closed form of the main text divides the expected numerator of nMSI by its expected denominator, which is a ratio of expectations with an error of order 1/*N*. The exact expectation follows by conditioning on the number *b* of non-self-reverse words, which is Binomial(*N*, *Q*), *Q* being the probability carried by non-self-reverse words. Given *b*, the denominator equals *b* and the total *m* of each pair is Binomial(*b*, *P*_pair_/*Q*), with *P*_pair_ = P(*w*) + P(rev *w*). The split of *m* between the two members is Binomial(*m*, ½) as before, so that E[|f(*w*) − f(rev *w*)| | *b*] = Σ_m_ P(*m* | *b*) MAD(*m*), with MAD(*m*) from Eq. 2. Hence E[nMSI] = Σ_b_ P(*b*) [1 − Σ_pairs_ Σ_m_ P(*m* | *b*) MAD(*m*)/*b*] / [1 − P(*b* = 0)], summed over *b* = 1, …, *N*, a finite sum. The index is undefined when *b* = 0, which has probability (1 − *Q*)*N*. It is implemented as parity.nmsi_expectation_conditional. Main-text Table 1 compares it with the closed form and with the mean over 400,000 simulated sequences (src/table1.py).

**S6. The eight mutagenesis conventions**

Each wild-type sequence was mutated under eight conventions, chosen to span the substitution designs in general use for the experimental abolition of G-quadruplex formation. Sequences were included if they contained only A, C, G and T, were at least 16 nt long and carried four or more tracts. The guanine tracts are defined as maximal runs of three or more guanines, and all tracts in a sequence are mutated unless the convention states otherwise.

1. **G→T, tract centre. In every tract, the guanine at position ⌊t/2⌋ + 1 of a tract of length t, counted from the 5′ end, is replaced by thymine. For odd t this is the central guanine. For even t it is the 3′-side member of the central pair.**
2. **G→A, tract centre.** As above, with adenine.
3. **G→C, tract centre.** As above, with cytosine.
4. **G→T, 5′ edge.** In every tract, the first guanine is replaced by thymine.
5. **G→T, 3′ edge.** In every tract, the last guanine is replaced by thymine.
6. **G→T, two tracts only.** The centre guanine of the first two tracts is replaced by thymine. The remaining tracts are left intact.
7. **First tract replaced by thymine.** Every guanine of the first tract is replaced by thymine, leaving sequence length unchanged.
8. **Whole-sequence scramble.** The bases of the entire sequence are permuted uniformly at random. This is a reference control rather than a mutagenesis design.

A mutant was included only if it both failed the Quadparser consensus and scored below its wild type on G4Hunter. The number of pairs surviving the check, and the size of the G4Hunter drop, are as per the convention in Supplementary Table S8.

**S7. Shuffle models**

Mononucleotide-preserving shuffles were generated by uniform permutation of the bases of a sequence, which holds base composition and length exactly while randomising all arrangement. Dinucleotide-preserving shuffles were generated by the Altschul–Erickson Eulerian-path construction, which holds all sixteen dinucleotide frequencies and both terminal bases exactly and samples uniformly among the sequences that share them, while randomising higher-order arrangement. Bootstrap intervals used 1,000 resamples for pooled AUCs (200 for the 23,040 A549 motifs; Supplementary Methods S1) and 2,000 for the classifiers, the Figure 5B recovery fractions, the placement tests, the kernel decomposition and the experimentally labelled set.

**S8. The paired per-pair null and its exact tail**

The wild type and its mutant, which have equal length, were aligned position by position and written as one sequence over the sixteen symbols (wild-type base, mutant base). That sequence was shuffled, uniformly for the mononucleotide null (1,000 draws) and by the Altschul–Erickson construction over the pair alphabet for the dinucleotide null (400 draws), then read back as a null wild type and a null mutant. For every pair i this gives the probability gi that the null wild type scores higher and the probability ti that the two tie. Each pair contributes 1, ½ or 0 to the concordance, with null probabilities gi, ti and 1 − gi − ti. The exact distribution of the sum was obtained by a convolution recursion in half-units, q′(h) = q(h)(1 − gi − ti) + q(h − 1)ti + q(h − 2)gi, starting from q(0) = 1. The reported p-value is the upper tail at the observed concordance, and the mean of gi + ti/2 is reported as the measured null. With no ties this reduces to the Poisson-binomial tail. With every probability equal to one half it reduces to the binomial sign test, which was verified numerically (Supplementary Table S6). The fair-coin comparison is the one-sided sign test on the untied pairs. Since gi and ti are estimated from a finite number of shuffles, the tail is an exact conditional. Two kinds of error in the gi were therefore examined under both nulls (Supplementary Table S10). Each moves probability between the outcomes ‘wild type higher’ and ‘mutant higher’ and leaves ti unchanged. The estimation error is independent across pairs. It was simulated by an independent normal perturbation with standard deviation 0.025 of every gi (kept within [0, 1 − ti]), recomputing the tail 1,000 times. Systematic misspecification of the null moves all pairs together. It was examined by displacing every gi by 0.05 in each direction. The outcome of both is given in Supplementary Table S10.

**S9. Additional analyses**

Placement tests. In the matched-placement test, within each of the 498 consensus-positive wild types, the same substitution was applied to every combination of one or two of its G≥3 tracts, at the same tract position (centre, 5′ edge or 3′ edge) and with the same new base. Each variant either fails the consensus (abolishing) or still satisfies it (retaining). The two kinds differ only in which tracts were hit and have identical composition. Which tracts were hit is, however, confounded with their length, because a substitution at the edge of a run of four or more guanines leaves a run of three and usually keeps the consensus. q was therefore also computed in two further ways. The first compares each abolishing variant only with retaining variants whose hit tracts have the same lengths, as a sorted tuple. The second compares each only with retaining variants whose hit tracts also have the same bases immediately 5′ and 3′ of each tract, a sequence end counted as its own symbol. Those flanks decide whether the boundary words a substitution creates are scored or cancel (seed 20261119; Supplementary Table S18; src/matched_placement_length.py). For each wild type with at least one variant of each kind, q is the mean over abolishing variants of P(score of a retaining variant > score of the abolishing variant), ties counted as one half. Mean q over wild types is reported with a 2,000-resample bootstrap interval over wild types (seed 20261115; Supplementary Table S17; src/matched_placement.py). An earlier, unmatched test placed the substitutions of each verified mutant at guanines chosen at random from the wild type and kept only distinct null mutants that still satisfy the consensus (up to 100 per pair, at most 4,000 attempts, seed 20261105; Supplementary Table S15; src/placement_null.py). It was repeated with null substitutions confined to tract guanines (seed 20261114), for pairs with at least 20 kept null mutants and weighted by their number (Supplementary Table S16; src/placement_null_variants.py). Only 40–62% of pairs could be tested, 219 of the 275 for G→T at the centre from the A549 set. The paired nulls of Supplementary Methods S8 were also applied to G4Hunter (src/g4hunter_paired_null.py). Separately, the mutagenesis results were recomputed on the 498 consensus-positive wild types from the stored per-pair nulls (Supplementary Table S9; src/consensus_positive_subset.py).

Kernel decomposition. The trinucleotide counts of each sequence, divided by the number of words (all 64), were split into three feature sets: (i) the 24 signed pair differences f(w) − f(rev w); (ii) the non-self-reverse fraction, which is the normalised denominator of nMSI and, with the differences, determines it; and (iii) the complementary 16 self-reverse word counts and 24 pair sums f(w) + f(rev w), which its numerator discards. A linear model cannot form the absolute differences, so these are given as a separate set. Each feature set was used to separate real sequence from its shuffles exactly as depicted in Figure 4B (the same sequences, shuffles, classifier and grouped cross-validation, with independent cross-validation splits), on the 538 mutagenesis wild types against 20 dinucleotide shuffles of each, and on a non-quadruplex control. The control is, for each wild type, a chromosome 21 fragment of the same length and GC content (within 0.03), taken from a random strand. It contains neither the permissive quadruplex motif ((G≥2 N1–7)₃ G≥2) nor any two G≥3 tracts within 7 nt, nor their complements, and is compared against 20 dinucleotide shuffles of each (528 fragments; seeds 20261116 and 20261117; Supplementary Table S20; src/kernel_decomposition.py).

Length-matched comparisons. Every coding sequence at least as long contributed one in-frame fragment of 8, 12, 16, 20, 30 or 60 codons at a random codon offset, paired with a non-coding window of the same length from the same loci. AUCs are means over 200 draws with 2.5–97.5% ranges (Supplementary Table S25). The clean 300-nt chromosome 21 windows were labelled by the presence of the permissive motif of four G≥2 tracts or of the canonical consensus on either strand, windows with and without a motif were matched on GC content within bins of 0.01, and AUCs were averaged over 50 random matchings (Supplementary Table S4; src/length_matched.py).

Planted features. Random sequences of 25, 40 and 60 nt were generated, 2,000 per class, at uniform or G-rich composition (pG = 0.40). A mirror repeat (a random segment of one quarter of the length followed by its reverse) was compared with the same segment followed by a permutation of itself. A sequence carrying four GGG tracts separated by loops of 1–7 nt was compared with a uniform random permutation of the same sequence, which has identical composition and retains tracts only by chance (seed 20261110; Supplementary Table S26; src/planted_control.py).

Decomposition of the chromosome 21 deficit. The 133,601 windows were grouped into GC bins of 0.02. Within each bin holding at least 200 windows (132,677 windows in all), three backgrounds were each used to simulate 1,000 sequences of 300 nt: an independent-base model, a reversible first-order chain fitted to the symmetrised pooled dinucleotide counts, and an unconstrained first-order chain fitted to the pooled counts. The CpG/GpC share was estimated in both orders of attribution: by re-simulating the unconstrained chain with only the CpG and GpC counts set to their mean, and by re-simulating the reversible chain with only those two counts restored to their observed values. Fitting was to pooled windows rather than to each window (seed 20261111; Supplementary Table S5; src/chr21_markov_decomposition.py).

**S10. Alternative pairings and longer words**

Only one property of the mirror relation was used in the derivation of the main text (Eqs. 2–3): that a word and its partner are the same letters rearranged. To determine what that property contributes, we repeated the derivation for a pairing that lacks it, the S₁ index, which pairs a word with its reverse complement (main-text ref. 4). Three things change under this substitution. First, no trinucleotide is its own reverse complement, so at odd word lengths all 64 words form 32 pairs, against 24 pairs and 16 excluded words for the mirror index. Second, the guanine-tract word GGG, excluded under the mirror pairing, becomes an ordinary member of the pair GGG↔CCC under S₁. Third, the reverse complement of a word is not a rearrangement of it, so the two are equally likely only where Chargaff’s second rule already holds for single bases.

The overlap constant κ of the sliding window also has a closed-form large-N limit. Under independent bases the signed difference of a pair, D = Σᵢ Yᵢ with Yᵢ = 1[the word at i is w] − 1[the word at i is rev w], has mean zero and per-position variance v = Var(Y₀) + 2 Σ_{h=1}^{k−1} Cov(Y₀, Y_h), the covariances arising only from overlapping words (main-text ref. 25). Because D is asymptotically normal, E|D| ≈ (2Nv/π)^{1/2} and the sliding-window baseline tends to 1 − C′/√N with C′ = Σ_pairs (2v/π)^{1/2}/Q. Hence κ∞ = C − C′, computed here by exact enumeration over strings of length 2k − 1 (src/closed_form.py, kappa_inf; src/kappa_inf.py).

**S11. Reversibility test of the background model**

The proposition that P(*w*) = P(rev *w*) under any stationary reversible first-order background was tested numerically as follows. Reversible chains were constructed from a symmetric joint dinucleotide table, J(*i*,*j*) = J(*j*,*i*), normalised to unity, with transition matrix *T*(*i*,*j*) = J(*i*,*j*) / Σ*_j_* J(*i*,*j*) and stationary distribution equal to the row sums. Unconstrained chains were drawn by normalising a matrix of independent uniform variates and obtaining the stationary distribution as the dominant left eigenvector. For each chain, P(w) and P(rev w) were evaluated for all 64 trinucleotides and the largest absolute difference recorded. The outcome over 400 chains of each kind is given in Supplementary Table S6. 20,000 sequences of 300 nt were generated from each of two reversible chains at uniform stationary composition, one with J(i,j) proportional to 1 + 9δij (self-transition probability 0.77) and one with J(i,j) proportional to 1 − δij (no base repeated), and 20,000 from independent uniform bases (src/reversible_memory.py).

### Supplementary Tables

**Supplementary Table S1.** The fourteen wild-type/mutant pairs of main-text ref. 21, compared against their own paired nulls (Supplementary Methods S2). Each mutant has the length of its wild type. The paired null is the concordance expected when the aligned wild type and mutant are shuffled together, uniformly (mono, 2,000 draws) or by the Altschul–Erickson construction over the pair alphabet (dinuc, 1,000 draws), with ties counted as one half. It preserves the composition of both members and the number and kind of the substitutions.

| **Gene** | **Length (nt)** | **Substituted positions** | **MSI wild type / mutant** | **MSI paired null, mono / dinuc** | **nMSI wild type / mutant** | **nMSI paired null, mono / dinuc** |
| --- | --- | --- | --- | --- | --- | --- |
| c-MYC | 27 | 9 | 0.973 / 0.727 | 0.994 / 0.997 | 0.923 / 0.471 | 0.867 / 0.958 |
| VEGF | 20 | 7 | 1.000 / 0.636 | 1.000 / 1.000 | 1.000 / 0.429 | 0.990 / 1.000 |
| BCL2 | 33 | 12 | 0.810 / 0.933 | 0.809 / 0.271 | 0.600 / 0.824 | 0.623 / 0.163 |
| HIF-1α | 31 | 4 | 0.939 / 1.000 | 0.750 / 0.445 | 0.667 / 1.000 | 0.520 / 0.496 |
| KRAS | 32 | 4 | 0.978 / 0.889 | 0.931 / 0.735 | 0.933 / 0.667 | 0.736 / 0.564 |
| BCR | 23 | 3 | 0.774 / 0.643 | 0.772 / 0.892 | 0.364 / 0.286 | 0.595 / 0.066 |
| c-KIT | 22 | 3 | 0.828 / 0.690 | 0.696 / 0.990 | 0.545 / 0.182 | 0.585 / 0.965 |
| MET | 35 | 2 | 0.857 / 0.766 | 0.828 / 0.974 | 0.588 / 0.421 | 0.634 / 0.831 |
| CARD11 | 49 | 12 | 0.870 / 0.853 | 0.839 / 0.710 | 0.640 / 0.421 | 0.559 / 0.881 |
| ACC1 | 25 | 10 | 0.909 / 0.875 | 0.859 / 0.699 | 0.769 / 0.714 | 0.638 / 0.414 |
| HRAS | 24 | 2 | 1.000 / 0.824 | 0.963 / 0.939 | 1.000 / 0.400 | 0.847 / 0.635 |
| ATG7 | 32 | 7 | 0.650 / 0.634 | 0.701 / 0.853 | 0.300 / 0.211 | 0.580 / 0.895 |
| MDM2 | 44 | 4 | 0.787 / 0.780 | 0.748 / 0.772 | 0.435 / 0.480 | 0.559 / 0.365 |
| ARID1A | 18 | 4 | 1.000 / 0.880 | 0.820 / 0.582 | 1.000 / 0.571 | 0.460 / 0.498 |

**Supplementary Table S2.** Composition of the three sequence collections from which the mutagenesis set was drawn. Quadparser-positive denotes a match to four guanine tracts of at least three guanines separated by loops of one to seven nucleotides. Quadparser-positive percentages are over all sequences in a collection. The last column counts sequences with four or more guanine tracts among those composed only of A, C, G and T, which form the mutagenesis set; one further reference-set sequence has four tracts but contains U and is excluded. The three counts sum to *n* = 538.

| **Collection** | ***n*** | **Median length (nt)** | **Length range (nt)** | **Median GC** | **Median G-tracts (≥3 G)** | **Quadparser-positive (%)** | **With ≥4 G-tracts** |
| --- | --- | --- | --- | --- | --- | --- | --- |
| G4Hunter reference set | 298 | 24 | 13–60 | 0.656 | 4.0 | 65.8 | 229 |
| A549 G-rich set | 300 | 28 | 16–68 | 0.818 | 4.0 | 100.0 | 295 |
| Oncogene-promoter panel | 14 | 29 | 18–49 | 0.772 | 4.0 | 85.7 | 14 |

**Supplementary Table S3.** Chromosome 21 analyses with repeats excluded. Here the window, GC/CpG and quadruplex analyses (not those of Supplementary Tables S4 and S5) are repeated on the soft-masked form of the same sequence (Homo_sapiens.GRCh38.dna_sm.chromosome.21.fa.gz). The 56.8% of non-gap bases masked as repeats are treated as unclean. p-values are descriptive, since the windows are not independent; every correlation shown has nominal p < 10⁻⁵.

| **Quantity** | **Repeats included (main text)** | **Repeats excluded** | **Windows, included / excluded** |
| --- | --- | --- | --- |
| Observed nMSI (mean z), 60 nt | 0.527 (−0.33) | 0.532 (−0.27) | 700 / 700 |
| Observed nMSI (mean z), 120 nt | 0.611 (−0.76) | 0.618 (−0.68) | 700 / 700 |
| Observed nMSI (mean z), 300 nt | 0.689 (−2.04) | 0.700 (−1.79) | 700 / 700 |
| Observed nMSI (mean z), 600 nt | 0.733 (−3.48) | 0.732 (−3.51) | 700 / 700 |
| Observed nMSI (mean z), 1,200 nt | 0.753 (−6.02) | 0.736 (−6.78) | 700 / 700 |
| Observed nMSI (mean z), 3,000 nt | 0.769 (−11.26) | 0.692 (−16.74)ᵃ | 700 / 187 |
| Deficit vs GC content, ρ | +0.409 | +0.506 | 133,601 / 40,482 |
| Deficit vs CpG under-representation, ρ | +0.157 | +0.159 | 133,601 / 40,482 |
| Deficit vs CpG under-representation, GC held constant, partial ρ | +0.322 | +0.428 | 133,601 / 40,482 |
| Windows with a quadruplex motif | 48% | 44% | 133,601 / 40,482 |
| Mean nMSI with / without a motif | 0.6716 / 0.7079 | 0.6688 / 0.7214 | 133,601 / 40,482 |
| Quadruplex density vs symmetry, ρ | −0.248 | −0.376 | 133,601 / 40,482 |
| GC content vs symmetry, ρ | −0.433 | −0.531 | 133,601 / 40,482 |
| Quadruplex density vs GC content, ρ | +0.676 | +0.741 | 133,601 / 40,482 |
| Quadruplex density vs symmetry, GC held constant, partial ρ | +0.069 | +0.023 | 133,601 / 40,482 |

**Supplementary Table S4.** Chromosome 21 windows of 300 nt with and without a quadruplex motif, matched on GC content. AUC for nMSI, for the symmetry deficit and for |G4Hunter|, as the mean and 2.5–97.5% range over 50 matchings; the range reflects the matching only and is not a confidence interval. Values above ½ mean higher in windows with a motif.

| **Motif** | **Windows with motif** | **Matched per class** | **nMSI** | **Deficit** | **\|G4Hunter\|** |
| --- | --- | --- | --- | --- | --- |
| permissive | 63459 | 30411 | 0.528 (0.526–0.530) | 0.473 (0.471–0.475) | 0.613 (0.611–0.615) |
| consensus | 4244 | 4111 | 0.538 (0.530–0.544) | 0.464 (0.457–0.472) | 0.719 (0.714–0.725) |

**Supplementary Table S5.** Decomposition of the chromosome 21 symmetry deficit at 300 nt (132,677 windows in GC bins of 0.02; Supplementary Methods S9). Each component is a difference in mean nMSI between simulated backgrounds, weighted over bins by window count. Reversible memory, non-reversibility and the residual sum to the total. The two CpG/GpC rows estimate the part of the non-reversibility due to CpG/GpC asymmetry, in the two orders of attribution. The residual includes between-window variation in first-order parameters at fixed GC as well as higher-order structure.

| **Component** | **Contribution to nMSI deficit** | **Share of deficit** |
| --- | --- | --- |
| Total deficit (independent bases − observed) | +0.0927 | 100% |
| Reversible first-order memory | −0.0020 | −2% |
| First-order non-reversibility | +0.0743 | 80% |
| CpG/GpC asymmetry, removed from the fitted chain | +0.0553 | 60% |
| CpG/GpC asymmetry, added to the reversible chain | +0.0325 | 35% |
| Residual beyond a bin-pooled first-order chain | +0.0204 | 22% |

**Supplementary Table S6.** Validation of every computational component used in this study (src/selftest.py, src/coding_comparators.py --selftest and src/si_compute.py).

| **Component** | **Test case** | **Result** |
| --- | --- | --- |
| MSI and nMSI, reference implementation | 298 reference-set sequences and one stored shuffle of each (MSI and nMSI computed with the original implementation used in main-text ref. 21; stored values deposited with the code) | Reproduced to machine precision; maximum absolute difference 5.55 × 10⁻¹⁷ across 1,192 stored values |
| G4Hunter, reimplementation | Human telomeric repeat, GGG(TTAGGG)₃ | 1.714 computed against 1.71 published |
| G4Hunter, reimplementation | c-MYC Pu27 | 2.593 computed against 2.59 published |
| G4Hunter, reimplementation | 298 reference-set sequences with stored scores | Pearson correlation 1.000000 against the stored values (src/si_compute.py, as for every row below unless stated) |
| Quadparser consensus | 298 reference-set sequences | 196 of 298 (65.8%) consensus-positive under G₃N₁₋₇ ×4; of the 102 consensus-negative sequences, the 98 composed only of A, C, G and T form the set used for the run-length analysis (three RNA sequences written with U and one containing N are excluded) |
| Exact tail of the concordance, ties as one half (dynamic programming) | All per-pair probabilities set to one half, no ties | 12 of 14 concordant pairs returns 0.00647, identical to the binomial sign test |
| Binomial mean absolute deviation, Eq. 2 | Direct enumeration for m = 1 … 55 | Identical in exact rational arithmetic; the floating-point implementation agrees to a relative error below 6 × 10⁻¹⁴ |
| Exact expectation, non-overlapping counts (Supplementary Methods S5) | Seven sample sizes from 10 to 500 words at uniform composition, against the mean of 400,000 simulated sequences | Agreement within 1.6 standard errors at every size; the closed form exceeds it by 0.0041 at 10 words and 0.0001 at 500 |
| Reversibility of the background model | 400 reversible and 400 unconstrained first-order chains | Largest \|P(w) − P(rev w)\| over the 64 trinucleotides: 1.4 × 10⁻¹⁷ for reversible chains against 9.0 × 10⁻² for unconstrained chains |
| Fickett position asymmetry, reimplementation (positional component of TESTCODE) | Cases whose values follow from the definition A(b) = max(n₀, n₁, n₂)/(min(n₀, n₁, n₂) + 1): (GAT)×10, (ACGT)×30; coding-like against random sequence | All expected values reproduced exactly; coding-like 39.7 against random 1.2. No published per-sequence reference values exist for this statistic |
| Hexamer log-likelihood ratio, reimplementation | Sign of the log ratio for class-specific hexamers; antisymmetry on exchanging the classes; out-of-fold AUC on codon-biased against random synthetic sequence | Expected signs; exact antisymmetry; out-of-fold AUC 0.992. No published per-sequence reference values exist for this statistic |

**Supplementary Table S7.** Parity indices across word length and pairing (Supplementary Methods S10). θ describes how the pair total divides between its two members (departure from one half at strand skew 0.4). κ is the single fitted overlap constant (least squares over ten log-spaced lengths from 60 to 6,000 nt, 20,000 simulated sequences per length), with the root-mean-square residual of that fit. The minimum length is that at which the sliding-window baseline, closed form plus κ/√N, reaches 0.50 (main-text Figure 2B).

| **k** | **Pairing** | **Pairs** | **Self-paired** | **θ departure at skew 0.4** | **κ** | **RMS residual** | **Minimum length, baseline 0.50** |
| --- | --- | --- | --- | --- | --- | --- | --- |
| 3 | mirror | 24 | 16 | 0.000 | 0.614 | 0.0001 | 51 nt |
| 3 | reverse complement | 32 | 0 | 0.427 | 0.188 | 0.0007 | — |
| 4 | mirror | 120 | 16 | 0.000 | 0.883 | 0.0024 | 221 nt |
| 4 | reverse complement | 120 | 16 | 0.467 | 0.052 | 0.0003 | — |
| 5 | mirror | 480 | 64 | 0.000 | 0.581 | 0.0079 | 1,057 nt |
| 5 | reverse complement | 512 | 0 | 0.486 | 0.263 | 0.0035 | — |

**Supplementary Table S8.** Verification of quadruplex abolition, by convention (Supplementary Methods S6). Pairs is the number retained. G4H, wild type and G4H, mutant are mean G4Hunter scores, and Drop their difference. ΔnMSI = 0 is the percentage of retained pairs for which the index changed by exactly zero, and Mean ΔnMSI the mean change. The null columns give the mean per-pair null of nMSI under each paired null.

| **Convention** | **Pairs** | **G4H, wild type** | **G4H, mutant** | **Drop** | **ΔnMSI = 0 (%)** | **Mean ΔnMSI (wild type − mutant)** | **Null, mono** | **Null, dinuc** |
| --- | --- | --- | --- | --- | --- | --- | --- | --- |
| G→T, tract centre | 532 | 1.822 | 0.447 | 1.375 | 21.1 | 0.0551 | 0.605 | 0.471 |
| G→A, tract centre | 535 | 1.822 | 0.447 | 1.375 | 23.7 | 0.0492 | 0.655 | 0.449 |
| G→C, tract centre | 536 | 1.823 | 0.282 | 1.541 | 28.5 | 0.038 | 0.624 | 0.428 |
| G→T, two tracts | 457 | 1.807 | 1.148 | 0.659 | 18.4 | 0.0727 | 0.572 | 0.419 |
| First tract ablated | 377 | 1.778 | 1.323 | 0.456 | 15.1 | 0.1153 | 0.584 | 0.701 |
| G→T, 3′ edge | 500 | 1.776 | 0.892 | 0.883 | 3.6 | 0.1735 | 0.606 | 0.732 |
| G→T, 5′ edge | 500 | 1.776 | 0.892 | 0.883 | 2.6 | 0.221 | 0.607 | 0.810 |
| whole-sequence scramble | 280 | 1.74 | 1.417 | 0.323 | 10.4 | -0.0788 | 0.500 | 0.378 |

**Supplementary Table S9.** Mutagenesis results for nMSI, restricted to the 498 wild types that satisfy the Quadparser consensus and recomputed from the stored per-pair nulls. The columns are as follows. n is the number of verified pairs and Δ = 0 the percentage of pairs with no change in nMSI. Concord. is the concordance, with ties counted as one half. p, fair is the one-sided sign test on untied pairs. Null, mono and Null, dinuc are the mean per-pair paired null, and p, mono and p, dinuc the exact upper tails against those nulls (Supplementary Methods S8).

| **Convention** | **n** | **Δ = 0 (%)** | **Concord. (%)** | **p, fair** | **Null, mono** | **p, mono** | **Null, dinuc** | **p, dinuc** |
| --- | --- | --- | --- | --- | --- | --- | --- | --- |
| G→T, tract centre | 492 | 20.1 | 59.7 | 9.5 × 10⁻⁷ | 0.608 | 0.717 | 0.469 | 6.9 × 10⁻¹² |
| G→A, tract centre | 495 | 22.4 | 56.1 | 0.001 | 0.654 | 1.000 | 0.453 | 2.6 × 10⁻⁹ |
| G→C, tract centre | 496 | 26.8 | 52.3 | 0.124 | 0.613 | 1.000 | 0.425 | 3.1 × 10⁻⁸ |
| G→T, two tracts | 417 | 19.9 | 67.0 | 2.3 × 10⁻¹⁵ | 0.573 | 6.1 × 10⁻⁶ | 0.415 | 4.6 × 10⁻³⁴ |
| First tract ablated | 337 | 16.0 | 73.0 | 2.6 × 10⁻²¹ | 0.586 | 2.2 × 10⁻⁹ | 0.699 | 0.007 |
| G→T, 3′ edge | 460 | 3.9 | 70.4 | 8.2 × 10⁻²⁰ | 0.609 | 4.1 × 10⁻⁶ | 0.730 | 0.994 |
| G→T, 5′ edge | 460 | 2.8 | 81.2 | 2.8 × 10⁻⁴⁵ | 0.610 | 4.3 × 10⁻²³ | 0.824 | 0.877 |
| Whole-sequence scramble | 256 | 9.0 | 44.3 | 0.975 | 0.499 | 0.970 | 0.377 | 0.001 |

**Supplementary Table S10.** Sensitivity of the exact tails to error in the per-pair paired nulls (Supplementary Methods S8). Every per-pair probability of the null wild type scoring higher was displaced together by 0.05, at the expense of the probability of the null mutant scoring higher and with the tie probability unchanged. This was done in the direction that weakens the result (+2 SE) and in the direction that strengthens it (−2 SE). The results of independent perturbation of every per-pair probability (standard deviation 0.025, 1,000 replicates) are in results/supplementary_tables/TableS10b_independent_error.csv.

| **Convention** | **Mono null: p as reported** | **Mono: +2 SE** | **Mono: −2 SE** | **Dinuc null: p as reported** | **Dinuc: +2 SE** | **Dinuc: −2 SE** |
| --- | --- | --- | --- | --- | --- | --- |
| G→T, tract centre | 0.472 | 0.993 | 0.00562 | 2.0 × 10⁻¹⁴ | 4.4 × 10⁻⁷ | 4.2 × 10⁻²⁴ |
| G→A, tract centre | 1 | 1 | 0.973 | 6.1 × 10⁻¹² | 9.7 × 10⁻⁶ | 5.5 × 10⁻²⁰ |
| G→C, tract centre | 1 | 1 | 0.985 | 1.1 × 10⁻⁹ | 2.4 × 10⁻⁴ | 5.5 × 10⁻¹⁷ |
| G→T, two tracts | 3.9 × 10⁻⁸ | 0.00114 | 9.2 × 10⁻¹⁵ | 1.9 × 10⁻⁴⁰ | 5.4 × 10⁻²⁷ | 1.5 × 10⁻⁵⁶ |
| First tract ablated | 2.4 × 10⁻¹¹ | 3.3 × 10⁻⁶ | 3.5 × 10⁻¹⁸ | 0.00169 | 0.114 | 1.5 × 10⁻⁸ |
| G→T, 3′ edge | 1.8 × 10⁻⁷ | 0.00361 | 5.7 × 10⁻¹⁴ | 0.987 | 1 | 0.0501 |
| G→T, 5′ edge | 2.0 × 10⁻²⁵ | 4.3 × 10⁻¹⁶ | 8.1 × 10⁻³⁷ | 0.478 | 0.972 | 9.2 × 10⁻⁵ |
| whole-sequence scramble | 0.985 | 1 | 0.675 | 0.0023 | 0.306 | 5.8 × 10⁻⁷ |

**Supplementary Table S11.** Composition-matched baselines of the 22 experimentally labelled sequences (Supplementary Methods S3). The composition baseline is the mean nMSI of 2,000 mononucleotide shuffles of the sequence itself; z is the observed nMSI against those shuffles. HIF1A is the HIF-1α promoter quadruplex of Supplementary Table S12.

| **Sequence** | **Folds** | **Length (nt)** | **G fraction** | **nMSI** | **Composition baseline** | **Baseline ≥ 0.50** | **nMSI ≥ 0.50** | **z vs own shuffles** |
| --- | --- | --- | --- | --- | --- | --- | --- | --- |
| c-MYC | yes | 27 | 0.74 | 0.923 | 0.671 | yes | yes | +1.23 |
| VEGF | yes | 20 | 0.80 | 1.000 | 0.892 | yes | yes | +0.86 |
| BCL2 | yes | 33 | 0.55 | 0.600 | 0.487 | no | yes | +0.73 |
| HIF1A | yes | 31 | 0.71 | 0.667 | 0.687 | yes | yes | −0.11 |
| KRAS | yes | 32 | 0.66 | 0.933 | 0.635 | yes | yes | +1.88 |
| BCR | yes | 23 | 0.61 | 0.364 | 0.472 | no | no | −0.55 |
| c-KIT | yes | 22 | 0.68 | 0.545 | 0.517 | yes | yes | +0.14 |
| MET | yes | 35 | 0.60 | 0.588 | 0.547 | yes | yes | +0.27 |
| CARD11 | yes | 49 | 0.65 | 0.640 | 0.595 | yes | yes | +0.34 |
| ACC1 | yes | 25 | 0.72 | 0.769 | 0.685 | yes | yes | +0.42 |
| HRAS | yes | 24 | 0.79 | 1.000 | 0.917 | yes | yes | +0.89 |
| ATG7 | yes | 32 | 0.50 | 0.300 | 0.485 | no | no | −1.23 |
| MDM2 | yes | 44 | 0.61 | 0.435 | 0.641 | yes | no | −1.52 |
| ARID1A | yes | 18 | 0.83 | 1.000 | 0.647 | yes | yes | +1.16 |
| MYC WT | yes | 48 | 0.67 | 0.750 | 0.606 | yes | yes | +1.04 |
| MYC MUT | no | 48 | 0.33 | 0.333 | 0.506 | yes | no | −1.49 |
| MYC MUT CORE | no | 48 | 0.54 | 0.429 | 0.555 | yes | no | −0.99 |
| MYC MUT MIN | no | 48 | 0.48 | 0.483 | 0.539 | yes | no | −0.46 |
| GPX4 G4 | yes | 32 | 0.62 | 0.364 | 0.582 | yes | no | −1.31 |
| mutGPX4 | no | 34 | 0.38 | 0.143 | 0.477 | no | no | −2.33 |
| CLIC4 G4 | yes | 30 | 0.50 | 0.556 | 0.484 | no | yes | +0.45 |
| mutCLIC4 | no | 28 | 0.39 | 0.267 | 0.453 | no | no | −1.16 |

**Supplementary Table S12.** The fourteen oncogene-promoter quadruplexes against three baselines, each at the sequence’s own length and base composition. iid is the mean and SD of nMSI over 20,000 sequences of independent bases drawn at that composition (seed 20261128). Analytic is the closed form at that length and composition plus κ∞/√N, where κ∞ is the large-N overlap constant at that composition (Supplementary Methods S10). Empirical is the mean and SD over 20,000 shuffles of the sequence itself. z (iid) and z (emp.) express the observed value against the iid and empirical nulls; skewness and excess kurtosis are those of the empirical null, and % at 1.000 is the percentage of shuffles that reach the ceiling value of the index.

| **Gene** | **L** | **G+C** | **nMSI** | **κ∞** | **Mean (an.)** | **Mean (iid)** | **SD (iid)** | **Mean (emp.)** | **SD (emp.)** | **Skew** | **Kurt.** | **% at 1.000** | **z (iid)** | **z (emp.)** |
| --- | --- | --- | --- | --- | --- | --- | --- | --- | --- | --- | --- | --- | --- | --- |
| c-MYC | 27 | 0.74 | 0.9231 | 1.223 | 0.7185 | 0.7066 | 0.210 | 0.6736 | 0.206 | −0.53 | 0.06 | 7.6 | +1.03 | +1.21 |
| VEGF | 20 | 1.00 | 1.0000 | 1.892 | 1.0247 | 0.8867 | 0.166 | 0.8936 | 0.120 | −1.38 | 4.60 | 47.1 | +0.68 | +0.89 |
| BCL2 | 33 | 0.67 | 0.6000 | 0.798 | 0.5178 | 0.5129 | 0.164 | 0.4822 | 0.154 | −0.01 | −0.20 | 0.0 | +0.53 | +0.76 |
| HIF-1α | 31 | 0.87 | 0.6667 | 1.138 | 0.7121 | 0.7066 | 0.187 | 0.6846 | 0.183 | −0.47 | 0.01 | 4.9 | −0.21 | −0.10 |
| KRAS | 32 | 0.69 | 0.9333 | 1.136 | 0.6885 | 0.6793 | 0.184 | 0.6331 | 0.157 | −0.14 | −0.03 | 1.4 | +1.38 | +1.92 |
| BCR | 23 | 0.70 | 0.3636 | 0.934 | 0.5486 | 0.5319 | 0.218 | 0.4745 | 0.193 | 0.04 | −0.19 | 0.6 | −0.77 | −0.57 |
| c-KIT | 22 | 0.77 | 0.5455 | 1.093 | 0.6066 | 0.5811 | 0.241 | 0.5163 | 0.208 | −0.07 | −0.22 | 1.5 | −0.15 | +0.14 |
| MET | 35 | 0.77 | 0.5882 | 0.904 | 0.5824 | 0.5781 | 0.167 | 0.5487 | 0.155 | −0.15 | −0.06 | 0.1 | +0.06 | +0.25 |
| CARD11 | 49 | 0.76 | 0.6400 | 0.976 | 0.6152 | 0.6167 | 0.141 | 0.5954 | 0.135 | −0.18 | −0.05 | 0.1 | +0.16 | +0.33 |
| ACC1 | 25 | 0.92 | 0.7692 | 1.226 | 0.7354 | 0.7158 | 0.213 | 0.6810 | 0.199 | −0.46 | −0.07 | 8.2 | +0.25 | +0.44 |
| HRAS | 24 | 1.00 | 1.0000 | 1.870 | 1.0166 | 0.9124 | 0.121 | 0.9173 | 0.092 | −1.19 | 3.43 | 47.8 | +0.72 | +0.89 |
| ATG7 | 32 | 0.66 | 0.3000 | 0.776 | 0.5191 | 0.5115 | 0.166 | 0.4830 | 0.152 | −0.03 | −0.13 | 0.0 | −1.28 | −1.21 |
| MDM2 | 44 | 0.84 | 0.4348 | 0.979 | 0.6702 | 0.6684 | 0.146 | 0.6463 | 0.135 | −0.34 | 0.12 | 0.2 | −1.61 | −1.56 |
| ARID1A | 18 | 0.89 | 1.0000 | 1.631 | 0.7966 | 0.7176 | 0.312 | 0.6470 | 0.309 | −0.58 | −0.65 | 25.9 | +0.91 | +1.14 |

**Supplementary Table S13.** Complete mutagenesis results. Each of the eight conventions is reported for nMSI against the paired mononucleotide null, for nMSI against the paired dinucleotide null, for MSI against the paired mononucleotide null, and for G4Hunter evaluated on the same pairs; mean Δ is the mean of the wild-type index minus the mutant index. The corrected p-value for G4Hunter was not computed for the scramble.

| **Convention** | **Index** | ***n*** | **Concord.** | **Null** | **p, fair** | **p, corrected** | **mean Δ (wild type − mutant)** |
| --- | --- | --- | --- | --- | --- | --- | --- |
| G→T, tract centre | nMSI | 532 | 60.7% | 0.605 | 1.5 × 10⁻⁸ | 0.472 | 0.0551 |
| G→T, tract centre | MSI | 532 | 53.7% | 0.781 | 0.0364 | 1 | 0.0133 |
| G→T, tract centre | nMSI, dinuc | 532 | 60.7% | 0.471 | 1.5 × 10⁻⁸ | 2.0 × 10⁻¹⁴ | 0.0551 |
| G→T, tract centre | G4Hunter | 532 | 100.0% | 1.000 | 7.1 × 10⁻¹⁶¹ | 1.000 | 1.3749 |
| G→A, tract centre | nMSI | 535 | 56.7% | 0.655 | 2.1 × 10⁻⁴ | 1 | 0.0492 |
| G→A, tract centre | MSI | 535 | 55.2% | 0.851 | 0.00389 | 1 | 0.0153 |
| G→A, tract centre | nMSI, dinuc | 535 | 56.7% | 0.449 | 2.1 × 10⁻⁴ | 6.1 × 10⁻¹² | 0.0492 |
| G→A, tract centre | G4Hunter | 535 | 100.0% | 1.000 | 8.9 × 10⁻¹⁶² | 1.000 | 1.3747 |
| G→C, tract centre | nMSI | 536 | 53.1% | 0.624 | 0.0509 | 1 | 0.0380 |
| G→C, tract centre | MSI | 536 | 54.4% | 0.819 | 0.0101 | 1 | 0.0138 |
| G→C, tract centre | nMSI, dinuc | 536 | 53.1% | 0.428 | 0.0509 | 1.1 × 10⁻⁹ | 0.0380 |
| G→C, tract centre | G4Hunter | 536 | 100.0% | 1.000 | 4.4 × 10⁻¹⁶² | 1.000 | 1.5412 |
| G→T, two tracts | nMSI | 457 | 68.5% | 0.572 | 4.2 × 10⁻¹⁹ | 3.9 × 10⁻⁸ | 0.0727 |
| G→T, two tracts | MSI | 457 | 60.9% | 0.744 | 2.3 × 10⁻⁷ | 1 | 0.0170 |
| G→T, two tracts | nMSI, dinuc | 457 | 68.5% | 0.419 | 4.2 × 10⁻¹⁹ | 1.9 × 10⁻⁴⁰ | 0.0727 |
| G→T, two tracts | G4Hunter | 457 | 100.0% | 1.000 | 2.7 × 10⁻¹³⁸ | 1.000 | 0.6593 |
| First tract ablated | nMSI | 377 | 73.6% | 0.584 | 1.3 × 10⁻²⁴ | 2.4 × 10⁻¹¹ | 0.1153 |
| First tract ablated | MSI | 377 | 68.8% | 0.742 | 4.2 × 10⁻¹⁵ | 0.997 | 0.0301 |
| First tract ablated | nMSI, dinuc | 377 | 73.6% | 0.701 | 1.3 × 10⁻²⁴ | 0.00169 | 0.1153 |
| First tract ablated | G4Hunter | 377 | 100.0% | 1.000 | 3.2 × 10⁻¹¹⁴ | 1.000 | 0.4555 |
| G→T, 3′ edge | nMSI | 500 | 71.0% | 0.606 | 1.9 × 10⁻²² | 1.8 × 10⁻⁷ | 0.1735 |
| G→T, 3′ edge | MSI | 500 | 89.3% | 0.777 | 9.2 × 10⁻⁷⁹ | 1.4 × 10⁻¹⁴ | 0.2144 |
| G→T, 3′ edge | nMSI, dinuc | 500 | 71.0% | 0.732 | 1.9 × 10⁻²² | 0.987 | 0.1735 |
| G→T, 3′ edge | G4Hunter | 500 | 100.0% | 1.000 | 3.1 × 10⁻¹⁵¹ | 1.000 | 0.8834 |
| G→T, 5′ edge | nMSI | 500 | 81.1% | 0.607 | 1.3 × 10⁻⁴⁸ | 2.0 × 10⁻²⁵ | 0.2210 |
| G→T, 5′ edge | MSI | 500 | 94.3% | 0.779 | 3.5 × 10⁻¹⁰⁵ | 5.9 × 10⁻³¹ | 0.2515 |
| G→T, 5′ edge | nMSI, dinuc | 500 | 81.1% | 0.810 | 1.3 × 10⁻⁴⁸ | 0.478 | 0.2210 |
| G→T, 5′ edge | G4Hunter | 500 | 100.0% | 1.000 | 3.1 × 10⁻¹⁵¹ | 1.000 | 0.8834 |
| whole-sequence scramble | nMSI | 280 | 43.8% | 0.500 | 0.989 | 0.985 | −0.0788 |
| whole-sequence scramble | MSI | 280 | 39.8% | 0.498 | 1 | 1 | −0.0641 |
| whole-sequence scramble | nMSI, dinuc | 280 | 43.8% | 0.378 | 0.989 | 0.0023 | −0.0788 |
| whole-sequence scramble | G4Hunter | 280 | 100.0% | — | 5.1 × 10⁻⁸⁵ | — | 0.3230 |

**Supplementary Table S14.** The mutagenesis experiment and the placement-matched test repeated on the 22,318 eligible A549 motifs (Supplementary Methods S1). (A) Mutagenesis, as in Supplementary Table S13: nMSI and MSI give the percentage of verified pairs in which the wild type scores above its mutant, ties one half (nMSI with a 2,000-resample bootstrap interval); ties is the percentage with no change in nMSI; p fair coin is the one-sided sign test on untied pairs; mono null and dinuc null give the concordance expected under the paired mononucleotide and dinucleotide nulls (200 and 100 paired draws per pair), and p mono and p dinuc the exact tail of the observed nMSI concordance under each; G4H is G4Hunter on the same pairs. (B) Placement-matched test, as in Supplementary Table S17: mean q over wild types with variants of both kinds, where q is the probability that a consensus-retaining variant scores above a consensus-abolishing one, ties one half, with a 2,000-resample bootstrap interval over wild types; all 22,318 wild types satisfy the consensus. As in Supplementary Table S17 the two kinds are not matched on the length of the tract hit (see Supplementary Table S18).

**(A) Mutagenesis**

| **Convention** | **Pairs** | **nMSI, % (95% CI)** | **Ties %** | **p fair coin** | **Mono null %** | **p mono** | **Dinuc null %** | **p dinuc** | **MSI %** | **G4H %** |
| --- | --- | --- | --- | --- | --- | --- | --- | --- | --- | --- |
| G→T centre | 22,286 | 60.8 (60.2–61.4) | 9.4 | 7.4e-254 | 65.7 | 1.000 | 48.2 | <1e-300 | 70.8 | 100.0 |
| G→T 3′ edge | 20,660 | 78.3 (77.7–78.8) | 0.8 | <1e-300 | 65.5 | <1e-300 | 79.8 | 1.000 | 92.5 | 100.0 |
| G→T 5′ edge | 20,660 | 89.7 (89.2–90.1) | 1.2 | <1e-300 | 65.6 | <1e-300 | 91.5 | 1.000 | 98.7 | 100.0 |
| G→A centre | 22,263 | 62.1 (61.5–62.7) | 10.7 | 5.4e-323 | 62.3 | 0.708 | 47.1 | <1e-300 | 67.1 | 100.0 |
| G→C centre | 22,284 | 59.8 (59.2–60.4) | 11.6 | 9.7e-213 | 55.3 | 4.2e-44 | 45.6 | <1e-300 | 61.1 | 100.0 |
| two tracts (G→T centre) | 17,640 | 62.8 (62.2–63.4) | 15.6 | 7.3e-304 | 61.4 | 2.4e-05 | 44.5 | <1e-300 | 69.9 | 100.0 |
| first tract ablated | 12,545 | 73.4 (72.7–74.1) | 15.1 | <1e-300 | 64.1 | 5.7e-120 | 72.2 | 2.8e-08 | 72.4 | 100.0 |
| whole-sequence scramble | 9,303 | 37.9 (37.0–38.8) | 5.3 | 1.000 | 50.0 | 1.000 | 36.0 | 6.7e-08 | 33.4 | 100.0 |

**(B) Placement-matched test**

| **Design** | **Wild types** | **nMSI** | **MSI** | **G4Hunter** |
| --- | --- | --- | --- | --- |
| G→T, centre, 1 tract | 8,815 | 0.515 (0.509–0.521) | 0.470 (0.464–0.476) | 0.509 (0.504–0.514) |
| G→T, centre, 2 tracts | 5,167 | 0.537 (0.531–0.542) | 0.488 (0.483–0.494) | 0.514 (0.509–0.519) |
| G→A, centre, 2 tracts | 5,167 | 0.537 (0.532–0.543) | 0.477 (0.472–0.483) | 0.514 (0.509–0.520) |
| G→C, centre, 2 tracts | 5,167 | 0.532 (0.527–0.538) | 0.467 (0.462–0.473) | 0.514 (0.509–0.520) |
| G→T, 5' edge, 1 tract | 15,899 | 0.521 (0.516–0.526) | 0.520 (0.515–0.525) | 0.350 (0.345–0.355) |
| G→T, 5' edge, 2 tracts | 13,670 | 0.529 (0.524–0.534) | 0.529 (0.524–0.534) | 0.337 (0.333–0.341) |
| G→T, 3' edge, 1 tract | 15,894 | 0.514 (0.509–0.519) | 0.513 (0.508–0.518) | 0.350 (0.344–0.355) |
| G→T, 3' edge, 2 tracts | 13,669 | 0.522 (0.517–0.527) | 0.522 (0.517–0.526) | 0.338 (0.333–0.342) |

**Supplementary Table S15.** Unmatched placement test (Supplementary Methods S9). For each designed convention, q is the mean over pairs of P(index of a consensus-positive null mutant > index of the abolished real mutant), with ties counted as one half and a 95% bootstrap interval; the null mutants carry the same substitutions at random guanines and still satisfy the Quadparser consensus.

| **Convention** | **Pairs** | **Pairs with a consensus-positive null mutant** | **nMSI** | **MSI** | **G4Hunter** |
| --- | --- | --- | --- | --- | --- |
| G→T, tract centre | 532 | 275 | 0.425 (0.388–0.464) | 0.318 (0.286–0.351) | 1.000 (1.000–1.000) |
| G→A, tract centre | 535 | 275 | 0.469 (0.431–0.509) | 0.355 (0.317–0.392) | 1.000 (1.000–1.000) |
| G→C, tract centre | 536 | 275 | 0.511 (0.471–0.551) | 0.411 (0.373–0.448) | 0.983 (0.971–0.992) |
| G→T, two tracts | 457 | 285 | 0.467 (0.431–0.501) | 0.345 (0.313–0.379) | 0.979 (0.973–0.985) |
| First tract ablated | 377 | 151 | 0.582 (0.524–0.638) | 0.328 (0.274–0.383) | 0.301 (0.249–0.354) |
| G→T, 3′ edge | 500 | 239 | 0.738 (0.695–0.782) | 0.846 (0.808–0.880) | 0.781 (0.745–0.816) |
| G→T, 5′ edge | 500 | 239 | 0.847 (0.815–0.878) | 0.947 (0.924–0.965) | 0.777 (0.740–0.814) |

**Supplementary Table S16.** Variants of the unmatched placement test (Supplementary Table S15). Mean q with 95% bootstrap interval over pairs. Tract guanines only confines null substitutions to guanines within G≥3 tracts. At least 20 kept is the main run restricted to pairs with at least 20 distinct kept null mutants. Weighted is the main run over all pairs, weighted by the number of distinct kept null mutants (no interval).

| **Variant** | **Convention** | **Pairs** | **nMSI** | **MSI** | **G4Hunter** |
| --- | --- | --- | --- | --- | --- |
| tract guanines only | G→T, tract centre | 192 | 0.433 (0.389–0.476) | 0.346 (0.305–0.386) | 1.000 (1.000–1.000) |
| tract guanines only | G→A, tract centre | 188 | 0.502 (0.452–0.549) | 0.403 (0.362–0.448) | 1.000 (0.999–1.000) |
| tract guanines only | G→C, tract centre | 190 | 0.549 (0.503–0.594) | 0.443 (0.400–0.485) | 0.979 (0.967–0.989) |
| tract guanines only | G→T, two tracts | 224 | 0.505 (0.467–0.545) | 0.364 (0.329–0.399) | 0.956 (0.943–0.968) |
| tract guanines only | First tract ablated | 66 | 0.641 (0.559–0.727) | 0.312 (0.236–0.396) | 0.000 (0.000–0.000) |
| tract guanines only | G→T, 3′ edge | 154 | 0.780 (0.729–0.830) | 0.866 (0.821–0.908) | 0.486 (0.426–0.548) |
| tract guanines only | G→T, 5′ edge | 154 | 0.886 (0.851–0.920) | 0.959 (0.933–0.981) | 0.494 (0.436–0.554) |
| at least 20 kept null mutants | G→T, tract centre | 194 | 0.389 (0.347–0.428) | 0.315 (0.277–0.356) | 1.000 (1.000–1.000) |
| weighted by kept null mutants | G→T, tract centre | 275 | 0.387 | 0.318 | 1.000 |
| at least 20 kept null mutants | G→A, tract centre | 198 | 0.461 (0.416–0.504) | 0.361 (0.322–0.403) | 1.000 (1.000–1.000) |
| weighted by kept null mutants | G→A, tract centre | 275 | 0.455 | 0.369 | 1.000 |
| at least 20 kept null mutants | G→C, tract centre | 198 | 0.488 (0.443–0.535) | 0.399 (0.355–0.442) | 0.989 (0.982–0.995) |
| weighted by kept null mutants | G→C, tract centre | 275 | 0.486 | 0.400 | 0.990 |
| at least 20 kept null mutants | G→T, two tracts | 154 | 0.458 (0.414–0.500) | 0.375 (0.334–0.414) | 0.965 (0.954–0.974) |
| weighted by kept null mutants | G→T, two tracts | 285 | 0.443 | 0.368 | 0.963 |
| at least 20 kept null mutants | First tract ablated | 69 | 0.500 (0.426–0.570) | 0.269 (0.211–0.325) | 0.229 (0.172–0.290) |
| weighted by kept null mutants | First tract ablated | 151 | 0.518 | 0.271 | 0.210 |
| at least 20 kept null mutants | G→T, 3′ edge | 171 | 0.760 (0.709–0.804) | 0.876 (0.837–0.912) | 0.734 (0.693–0.775) |
| weighted by kept null mutants | G→T, 3′ edge | 239 | 0.773 | 0.885 | 0.713 |
| at least 20 kept null mutants | G→T, 5′ edge | 169 | 0.864 (0.830–0.897) | 0.952 (0.928–0.972) | 0.723 (0.680–0.765) |
| weighted by kept null mutants | G→T, 5′ edge | 239 | 0.856 | 0.948 | 0.707 |

**Supplementary Table S17.** Placement-matched comparison of consensus-abolishing and consensus-retaining variants of the 498 consensus-positive wild types (Supplementary Methods S9). The same substitution, at the same tract position and with the same new base, is applied to every combination of one or two tracts. Mean q = P(score of a retaining variant > score of an abolishing variant), with ties counted as one half and a 95% bootstrap interval over wild types. A value q > ½ means that the score ranks retaining above abolishing variants. Wild types contribute only if they have variants of both kinds; “of which A549” counts those from the A549 G-rich set. The two kinds are not matched on the length of the tract hit (see Supplementary Table S18).

| **Design** | **Wild types** | **of which A549** | **nMSI** | **MSI** | **G4Hunter** |
| --- | --- | --- | --- | --- | --- |
| G→T, centre, 1 tract | 144 | 128 | 0.481 (0.430–0.530) | 0.432 (0.385–0.481) | 0.519 (0.471–0.567) |
| G→T, centre, 2 tracts | 88 | 81 | 0.512 (0.473–0.553) | 0.474 (0.433–0.515) | 0.497 (0.451–0.542) |
| G→A, centre, 2 tracts | 88 | 81 | 0.527 (0.487–0.571) | 0.468 (0.426–0.510) | 0.497 (0.453–0.541) |
| G→C, centre, 2 tracts | 88 | 81 | 0.531 (0.493–0.570) | 0.472 (0.431–0.511) | 0.497 (0.451–0.540) |
| G→T, 5' edge, 1 tract | 267 | 215 | 0.526 (0.492–0.559) | 0.518 (0.485–0.551) | 0.340 (0.300–0.379) |
| G→T, 5' edge, 2 tracts | 223 | 187 | 0.522 (0.487–0.558) | 0.519 (0.481–0.554) | 0.315 (0.280–0.350) |
| G→T, 3' edge, 1 tract | 270 | 217 | 0.512 (0.474–0.549) | 0.504 (0.467–0.543) | 0.341 (0.303–0.382) |
| G→T, 3' edge, 2 tracts | 219 | 184 | 0.506 (0.464–0.545) | 0.503 (0.464–0.542) | 0.328 (0.292–0.363) |

**Supplementary Table S18.** Placement-matched test matched also on the length of the tract hit and on its flanking bases (Supplementary Methods S9). The designs and q are as in Supplementary Tables S14B and S17, except that each abolishing variant is compared only with retaining variants of the same wild type whose hit tracts have the same lengths. Wild types are counted only if at least one abolishing variant has a length-matched retaining variant. The third column gives the mean length of the hit tracts over all variants of each class, before this matching. The last three columns match each abolishing variant also on the base immediately 5′ and 3′ of each hit tract. Intervals are 2,000-resample bootstraps over wild types.

| **Set** | **Design** | **Hit tract length, abolishing / retaining (nt)** | **Wild types (length-matched)** | **nMSI** | **MSI** | **G4Hunter (equal by construction)** | **Wild types (length- and flank-matched)** | **nMSI, flank-matched** | **MSI, flank-matched** |
| --- | --- | --- | --- | --- | --- | --- | --- | --- | --- |
| pooled 538 | G→T, centre, 1 tract | 3.41 / 3.77 | 110 | 0.452 (0.397–0.506) | 0.443 (0.389–0.496) | 0.500 (0.500–0.500) | 18 | 0.500 (0.500–0.500) | 0.500 (0.500–0.500) |
| pooled 538 | G→T, centre, 2 tracts | 3.49 / 3.81 | 83 | 0.461 (0.411–0.511) | 0.447 (0.397–0.499) | 0.500 (0.500–0.500) | 37 | 0.500 (0.500–0.500) | 0.500 (0.500–0.500) |
| pooled 538 | G→A, centre, 2 tracts | 3.49 / 3.81 | 83 | 0.494 (0.447–0.538) | 0.490 (0.441–0.537) | 0.500 (0.500–0.500) | 37 | 0.500 (0.500–0.500) | 0.500 (0.500–0.500) |
| pooled 538 | G→C, centre, 2 tracts | 3.49 / 3.81 | 83 | 0.482 (0.430–0.533) | 0.469 (0.419–0.516) | 0.500 (0.500–0.500) | 37 | 0.500 (0.500–0.500) | 0.500 (0.500–0.500) |
| pooled 538 | G→T, 5' edge, 1 tract | 3.05 / 3.98 | 93 | 0.526 (0.456–0.597) | 0.513 (0.439–0.586) | 0.500 (0.500–0.500) | 13 | 0.385 (0.192–0.577) | 0.327 (0.154–0.519) |
| pooled 538 | G→T, 5' edge, 2 tracts | 3.28 / 3.94 | 107 | 0.576 (0.520–0.630) | 0.563 (0.506–0.618) | 0.500 (0.500–0.500) | 30 | 0.446 (0.334–0.554) | 0.418 (0.312–0.519) |
| pooled 538 | G→T, 3' edge, 1 tract | 3.05 / 3.98 | 95 | 0.517 (0.444–0.597) | 0.523 (0.453–0.600) | 0.500 (0.500–0.500) | 17 | 0.471 (0.353–0.588) | 0.471 (0.353–0.588) |
| pooled 538 | G→T, 3' edge, 2 tracts | 3.28 / 3.94 | 107 | 0.527 (0.464–0.593) | 0.533 (0.473–0.596) | 0.500 (0.500–0.500) | 33 | 0.431 (0.342–0.513) | 0.460 (0.363–0.553) |
| A549 eligible | G→T, centre, 1 tract | 3.55 / 3.75 | 7,020 | 0.473 (0.466–0.481) | 0.466 (0.459–0.473) | 0.500 (0.500–0.500) | 1,164 | 0.500 (0.500–0.500) | 0.500 (0.500–0.500) |
| A549 eligible | G→T, centre, 2 tracts | 3.59 / 3.77 | 4,811 | 0.497 (0.491–0.503) | 0.492 (0.486–0.498) | 0.500 (0.500–0.500) | 2,115 | 0.500 (0.500–0.500) | 0.500 (0.500–0.500) |
| A549 eligible | G→A, centre, 2 tracts | 3.59 / 3.77 | 4,811 | 0.495 (0.489–0.502) | 0.480 (0.473–0.486) | 0.500 (0.500–0.500) | 2,115 | 0.500 (0.500–0.500) | 0.500 (0.500–0.500) |
| A549 eligible | G→C, centre, 2 tracts | 3.59 / 3.77 | 4,811 | 0.490 (0.484–0.497) | 0.473 (0.466–0.479) | 0.500 (0.500–0.500) | 2,115 | 0.500 (0.500–0.500) | 0.500 (0.500–0.500) |
| A549 eligible | G→T, 5' edge, 1 tract | 3.07 / 3.96 | 5,937 | 0.556 (0.546–0.564) | 0.556 (0.547–0.565) | 0.500 (0.500–0.500) | 854 | 0.476 (0.455–0.500) | 0.480 (0.458–0.503) |
| A549 eligible | G→T, 5' edge, 2 tracts | 3.37 / 3.91 | 6,790 | 0.567 (0.559–0.574) | 0.569 (0.562–0.575) | 0.500 (0.500–0.500) | 1,517 | 0.482 (0.467–0.497) | 0.487 (0.471–0.502) |
| A549 eligible | G→T, 3' edge, 1 tract | 3.07 / 3.96 | 5,934 | 0.532 (0.522–0.541) | 0.529 (0.521–0.538) | 0.500 (0.500–0.500) | 865 | 0.497 (0.473–0.520) | 0.490 (0.465–0.513) |
| A549 eligible | G→T, 3' edge, 2 tracts | 3.37 / 3.91 | 6,790 | 0.554 (0.546–0.562) | 0.552 (0.544–0.559) | 0.500 (0.500–0.500) | 1,534 | 0.501 (0.484–0.517) | 0.499 (0.483–0.514) |

**Supplementary Table S19.** Complete single-substitution scan. Every single-base substitution at every position of every guanine tract (three or more G) across all 538 sequences (25,452 substitutions), classified by whether it raised, lowered or did not change nMSI, with Δ taken as mutant minus wild type.

| **Position** | **Substitution** | ***n*** | **Raises (%)** | **No change (%)** | **Lowers (%)** | **Mean ΔnMSI (mutant − wild type)** |
| --- | --- | --- | --- | --- | --- | --- |
| 3′ edge | G→A | 2,429 | 36.8 | 8.2 | 55.0 | −0.0406 |
| 3′ edge | G→C | 2,429 | 22.5 | 15.7 | 61.8 | −0.0699 |
| 3′ edge | G→T | 2,429 | 38.3 | 15.5 | 46.2 | −0.0138 |
| 5′ edge | G→A | 2,429 | 26.1 | 9.9 | 64.0 | −0.0674 |
| 5′ edge | G→C | 2,429 | 41.6 | 12.8 | 45.6 | −0.0214 |
| 5′ edge | G→T | 2,429 | 26.2 | 16.8 | 57.0 | −0.0420 |
| tract interior | G→A | 3,626 | 25.9 | 29.3 | 44.8 | −0.0403 |
| tract interior | G→C | 3,626 | 27.7 | 32.3 | 39.9 | −0.0337 |
| tract interior | G→T | 3,626 | 25.9 | 29.7 | 44.5 | −0.0365 |

**Supplementary Table S20.** Cross-validated AUC (95% bootstrap interval over source sequences) for separating real sequence from its shuffles, using feature sets taken from the trinucleotide counts. These are the signed pair differences and the non-self-reverse fraction (the normalised denominator of nMSI), which together determine nMSI, and the self-reverse counts and pair sums, which its numerator discards. The last column is a non-quadruplex control. It uses chromosome 21 fragments matched to each of the 538 wild types in length and GC content, containing neither the permissive quadruplex motif nor two G≥3 tracts within 7 nt (n = 528). Protocol as in Figure 4B (Supplementary Methods S9), with independent cross-validation splits.

| **Feature set** | **Features** | **98 reference, vs mono** | **98 reference, vs dinuc** | **538 wild types, vs dinuc** | **chr21 control, vs dinuc** |
| --- | --- | --- | --- | --- | --- |
| nMSI alone | 1 | 0.484 (0.440–0.528) | 0.513 (0.486–0.543) | 0.544 (0.531–0.554) | 0.519 (0.504–0.535) |
| non-self-reverse fraction (1) | 1 | 0.544 (0.500–0.594) | 0.557 (0.521–0.595) | 0.609 (0.594–0.623) | 0.535 (0.519–0.552) |
| signed pair differences (24) | 24 | 0.566 (0.514–0.632) | 0.528 (0.487–0.575) | 0.542 (0.525–0.564) | 0.520 (0.498–0.544) |
| signed pair differences + non-self-reverse fraction (25) | 25 | 0.561 (0.503–0.625) | 0.549 (0.505–0.598) | 0.619 (0.605–0.637) | 0.540 (0.519–0.562) |
| absolute pair differences (24) | 24 | 0.559 (0.498–0.612) | 0.543 (0.494–0.591) | 0.576 (0.553–0.596) | 0.502 (0.480–0.526) |
| self-reverse word counts (16) | 16 | 0.656 (0.597–0.716) | 0.572 (0.524–0.630) | 0.634 (0.620–0.650) | 0.535 (0.518–0.556) |
| pair sums (24) | 24 | 0.671 (0.627–0.723) | 0.584 (0.538–0.636) | 0.691 (0.672–0.710) | 0.552 (0.536–0.574) |
| self-reverse counts + pair sums (40) | 40 | 0.732 (0.678–0.787) | 0.633 (0.587–0.693) | 0.748 (0.734–0.765) | 0.551 (0.532–0.574) |
| all 64 word counts | 64 | 0.726 (0.678–0.791) | 0.623 (0.587–0.692) | 0.748 (0.736–0.767) | 0.557 (0.538–0.583) |

**Supplementary Table S21.** The A549 analyses of the main text, applied to every guanine-strand motif of the A549 peak table (Supplementary Methods S1). Four sets are reported: all 23,040 motifs with defined nMSI; the 22,667 distinct sequences among them; the first 300 in table order (the A549 G-rich set, all from chromosome 1), recomputed here with fresh shuffles; and the remaining 22,740. Shuffle comparisons use each sequence’s own shuffles. AUC is the pooled Mann–Whitney AUC of real values against all shuffled values, with a 95% interval from 200 resamples of sequences. Outscoring counts ties as one half. Wilcoxon tests compare each real value with the mean of its shuffles. The ratio of the shuffle-mean correlation to the real correlation is given for comparison with Supplementary Table S22.

| **Quantity** | **All motifs** | **Distinct sequences** | **First 300 (chr1)** | **Remainder** |
| --- | --- | --- | --- | --- |
| Sequences (n) | 23,040 | 22,667 | 300 | 22,740 |
| Interior G≥3 runs with identical flanks (%) | 41.1 | 41.0 | 36.8 | 41.1 |
| Share of nMSI numerator from boundary words (%) | 35.4 | 35.3 | 35.4 | 35.4 |
| Δ number of G-runs, real − shuffles | -0.49 | -0.51 | -0.77 | -0.49 |
| Spearman ρ, Δ nMSI vs Δ G-runs | +0.221 | +0.221 | +0.280 | +0.220 |
| AUC real vs own mononucleotide shuffles, nMSI (95% interval) | 0.463 (0.460–0.466) | 0.463 (0.460–0.467) | 0.432 (0.403–0.459) | 0.464 (0.460–0.467) |
| own mononucleotide shuffles outscored, nMSI (%, ties one half) | 46.1 | 46.1 | 42.8 | 46.2 |
| paired Wilcoxon p, nMSI | 3.7e-66 | 1.9e-68 | 1.7e-04 | 9.4e-64 |
| AUC real vs own mononucleotide shuffles, MSI (95% interval) | 0.419 (0.416–0.422) | 0.419 (0.416–0.422) | 0.390 (0.365–0.415) | 0.420 (0.416–0.423) |
| own mononucleotide shuffles outscored, MSI (%, ties one half) | 40.1 | 40.0 | 36.9 | 40.2 |
| paired Wilcoxon p, MSI | <1e-300 | <1e-300 | 1.4e-12 | <1e-300 |
| AUC real vs own dinucleotide shuffles, nMSI (95% interval) | 0.529 (0.527–0.531) | 0.530 (0.528–0.532) | 0.529 (0.514–0.546) | 0.529 (0.526–0.531) |
| own dinucleotide shuffles outscored, nMSI (%, ties one half) | 55.2 | 55.3 | 54.6 | 55.2 |
| paired Wilcoxon p, nMSI | <1e-300 | <1e-300 | 5.9e-06 | <1e-300 |
| AUC real vs own dinucleotide shuffles, MSI (95% interval) | 0.487 (0.486–0.489) | 0.488 (0.487–0.490) | 0.484 (0.472–0.495) | 0.487 (0.486–0.489) |
| own dinucleotide shuffles outscored, MSI (%, ties one half) | 46.4 | 46.5 | 45.6 | 46.5 |
| paired Wilcoxon p, MSI | 8.8e-38 | 9.1e-35 | 0.024 | 8.3e-37 |
| Spearman ρ, MSI vs G4Hunter | +0.407 | +0.399 | +0.405 | +0.407 |
| Spearman ρ, nMSI vs G4Hunter | +0.232 | +0.220 | +0.229 | +0.232 |
| nMSI mean of 1,000 mononucleotide shuffles vs G4Hunter | +0.274 | +0.270 | +0.263 | +0.274 |
| nMSI mean of 200 dinucleotide shuffles vs G4Hunter | +0.199 | +0.192 | +0.197 | +0.199 |
| ratio of shuffle-mean ρ to real ρ, mono / dinuc (%; see Supplementary Table S22) | 118 / 86 | 123 / 87 | 115 / 86 | 118 / 86 |

**Supplementary Table S22.** Correlation of each index with G4Hunter, for the real index and for single shuffles (Supplementary Methods S2). One shuffle is the Spearman ρ of the index of a single shuffle of each sequence with the wild-type G4Hunter score, given as the mean and 2.5–97.5% range over 200 replicate draws. Share is that mean as a percentage of the real ρ, with a 95% bootstrap interval over sequences. Dispersion ratio is the SD of the real index about its composition expectation divided by that of a single shuffle. The variance-matched share rescales each shuffle’s deviation by that ratio. Partial ρ is the correlation of the real index with G4Hunter, holding constant the sequence’s composition-expected index (the mean over its own mononucleotide or dinucleotide shuffles).

| **Set** | **Index** | **ρ, real** | **ρ, one mono shuffle (95% range)** | **ρ, one dinuc shuffle (95% range)** | **Share, mono (95% bootstrap CI; %)** | **Share, dinuc (95% bootstrap CI; %)** | **Dispersion ratio, mono / dinuc** | **Variance-matched share, mono / dinuc (%)** | **Partial ρ \| mono mean (p)** | **Partial ρ \| dinuc mean (p)** |
| --- | --- | --- | --- | --- | --- | --- | --- | --- | --- | --- |
| G4Hunter reference set (n = 294) | nMSI | +0.254 | +0.118 (+0.031 to +0.206) | +0.195 (+0.147 to +0.234) | 46 (16–72) | 76 (59–93) | 1.47 / 0.96 | 38 / 75 | +0.165 (p = 0.005) | +0.136 (p = 0.019) |
| G4Hunter reference set (n = 294) | MSI | +0.333 | +0.297 (+0.232 to +0.366) | +0.313 (+0.281 to +0.345) | 89 (72–114) | 94 (86–106) | 2.15 / 1.51 | 53 / 89 | +0.056 (p = 0.337) | +0.089 (p = 0.128) |
| A549 motifs (n = 23,040) | nMSI | +0.232 | +0.132 (+0.119 to +0.144) | +0.165 (+0.158 to +0.173) | 57 (54–60) | 71 (69–74) | 1.09 / 0.93 | 53 / 72 | +0.112 (p < 1e-60) | +0.131 (p < 1e-60) |
| A549 motifs (n = 23,040) | MSI | +0.407 | +0.400 (+0.392 to +0.409) | +0.389 (+0.384 to +0.393) | 98 (96–100) | 96 (94–97) | 1.35 / 1.07 | 81 / 94 | −0.024 (p = 2.9e−04) | +0.027 (p = 4.3e−05) |

**Supplementary Table S23.** Each score used as a classifier of experimentally established folding on the 17 quadruplexes and 5 non-forming sequences of the evaluation set of main-text ref. 21 (Supplementary Methods S3). Reported are the AUC with a 95% bootstrap interval stratified by class, and the sensitivity and specificity of the criterion nMSI ≥ 0.50 proposed there. The row “Mean nMSI of own mononucleotide shuffles” gives the composition-expected nMSI of each sequence.

| **Score** | **AUC (95% interval)** |
| --- | --- |
| MSI | 0.941 (0.824–1.000) |
| nMSI | 0.906 (0.753–1.000) |
| nMSI z-score against own mononucleotide shuffles | 0.871 (0.694–0.988) |
| Mean nMSI of own mononucleotide shuffles (composition only) | 0.812 (0.600–0.965) |
| G4Hunter | 0.988 (0.929–1.000) |
| Quadparser consensus | 0.912 (0.824–1.000) |
| Guanine fraction | 0.976 (0.894–1.000) |
| Number of G≥3 tracts | 0.982 (0.918–1.000) |
| nMSI ≥ 0.50: sensitivity | 0.765 |
| nMSI ≥ 0.50: specificity | 1.000 |

**Supplementary Table S24.** The five published wild-type/mutant pairs for which sequences are available, drawn from the MYC CRISPR-edited series and the GPX4 and CLIC4 pairs. The measured per-pair null is P(shuffled wild type > shuffled mutant), estimated from 20,000 mononucleotide-preserving shuffles of each member shuffled independently, with ties counted as one half. Two of the five pairs differ in length, so the paired construction of Supplementary Methods S8 cannot be applied. z is the observed index against the sequence’s own shuffle distribution.

| **Wild type / mutant** | **nMSI, wild type** | **nMSI, mutant** | **Wild type higher** | **Measured per-pair null, nMSI** | **Measured per-pair null, MSI** | **z, wild type** | **z, mutant** |
| --- | --- | --- | --- | --- | --- | --- | --- |
| MYC WT / MYC MUT | 0.750 | 0.333 | yes | 0.717 | 0.954 | 1.02 | −1.47 |
| MYC WT / MUT CORE | 0.750 | 0.429 | yes | 0.622 | 0.822 | 1.02 | −0.99 |
| MYC WT / MUT MIN | 0.750 | 0.483 | yes | 0.654 | 0.890 | 1.02 | −0.45 |
| GPX4 G4 / mutGPX4 | 0.364 | 0.143 | yes | 0.705 | 0.888 | −1.37 | −2.30 |
| CLIC4 G4 / mutCLIC4 | 0.556 | 0.267 | yes | 0.569 | 0.650 | 0.45 | −1.14 |

**Supplementary Table S25.** Coding sequence cut to quadruplex lengths. AUC for separating in-frame coding fragments from length-matched non-coding windows of the same loci (mean over 200 draws, 2.5–97.5% range).

| **Length (codons / nt)** | **Coding sequences** | **Frame-resolved** | **Frame-free** | **Fickett** |
| --- | --- | --- | --- | --- |
| 8 / 24 | 1076 | 0.533 (0.515–0.552) | 0.534 (0.509–0.554) | 0.687 (0.667–0.710) |
| 12 / 36 | 1076 | 0.563 (0.540–0.583) | 0.537 (0.512–0.564) | 0.717 (0.699–0.735) |
| 16 / 48 | 1076 | 0.589 (0.566–0.613) | 0.540 (0.515–0.561) | 0.739 (0.720–0.758) |
| 20 / 60 | 1076 | 0.611 (0.592–0.631) | 0.543 (0.522–0.564) | 0.765 (0.745–0.783) |
| 30 / 90 | 1076 | 0.652 (0.631–0.671) | 0.554 (0.529–0.581) | 0.814 (0.797–0.828) |
| 60 / 180 | 1074 | 0.762 (0.741–0.778) | 0.593 (0.572–0.615) | 0.896 (0.883–0.909) |

**Supplementary Table S26.** Planted features in random sequence (2,000 sequences per class). AUC of nMSI, and of G4Hunter for the guanine-tract feature, for the planted feature against a control of identical composition. The control is, for the mirror repeat, the same segment followed by a permutation of itself, and for the guanine tracts, a uniform permutation of the whole sequence. Values below ½ mean the feature lowers the score (Supplementary Methods S9).

| **Background** | **Length (nt)** | **Feature** | **nMSI** | **G4Hunter** |
| --- | --- | --- | --- | --- |
| uniform | 25 | mirror repeat | 0.817 | — |
| uniform | 25 | guanine tracts | 0.450 | 0.662 |
| uniform | 40 | mirror repeat | 0.875 | — |
| uniform | 40 | guanine tracts | 0.453 | 0.731 |
| uniform | 60 | mirror repeat | 0.878 | — |
| uniform | 60 | guanine tracts | 0.460 | 0.737 |
| G-rich | 25 | mirror repeat | 0.778 | — |
| G-rich | 25 | guanine tracts | 0.445 | 0.613 |
| G-rich | 40 | mirror repeat | 0.844 | — |
| G-rich | 40 | guanine tracts | 0.424 | 0.651 |
| G-rich | 60 | mirror repeat | 0.865 | — |
| G-rich | 60 | guanine tracts | 0.436 | 0.639 |

### Supplementary Figures

**Supplementary Figure S1.** Empirical null distributions of the fourteen promoter quadruplexes. Each panel shows the distribution of nMSI over 20,000 composition-matched shuffles of one sequence, with the observed value (solid line) and the mean nMSI of 20,000 independent-base sequences of the same length and composition (dashed line; Supplementary Table S12). The percentage of shuffles at the ceiling value of 1.000 is given where it exceeds 5%.

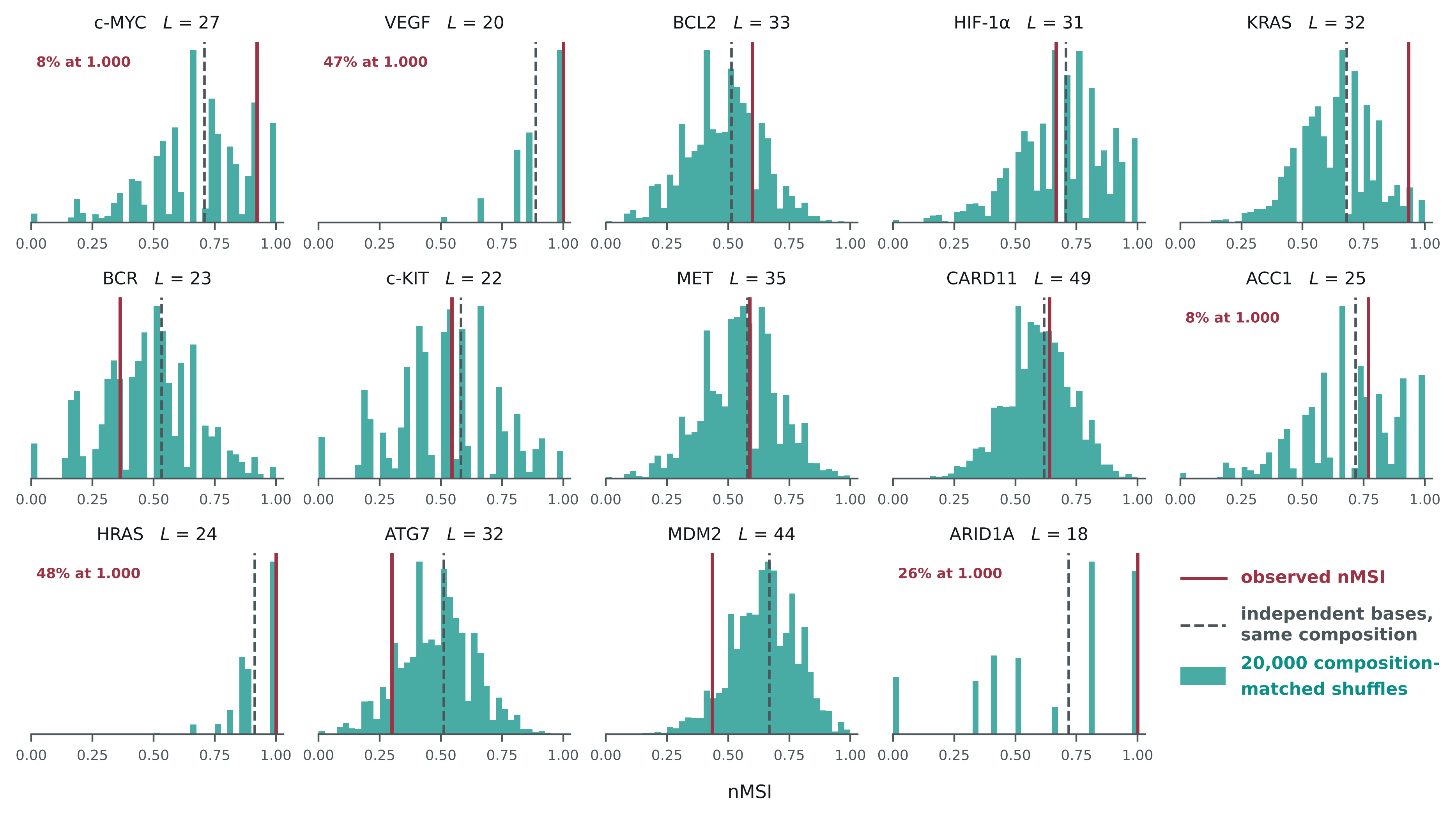

**Supplementary Figure S2.** Distribution of the change in nMSI, wild type minus mutant, over all verified wild-type/mutant pairs, one panel per mutagenesis convention. The bar at exactly zero is shown in red and its height is given as a percentage in each panel title.

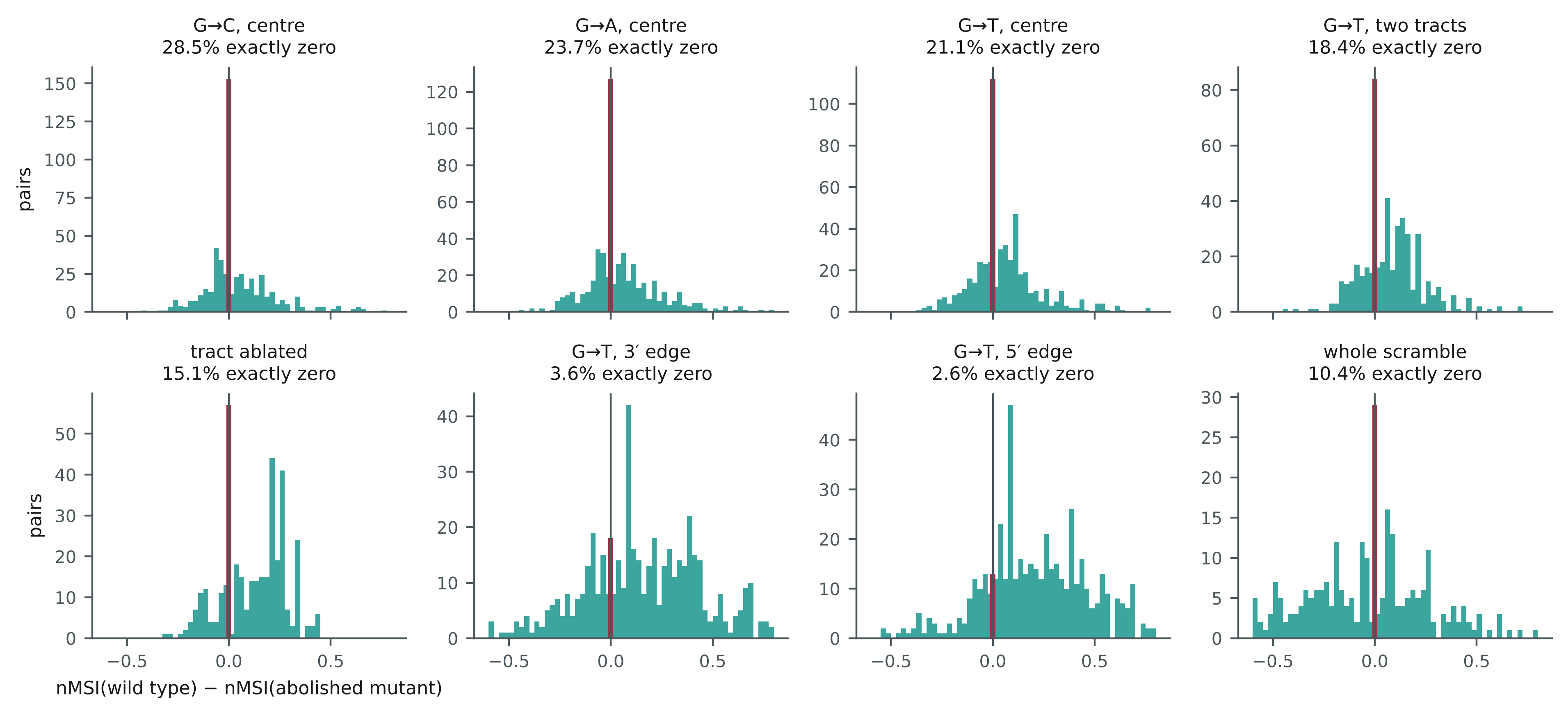

**Supplementary Figure S3.** Complete single-substitution scan of every guanine tract. (A) Percentage of substitutions that raise, lower or leave unchanged nMSI, by position within the tract. (B) Mean change in nMSI by position and substituted base.

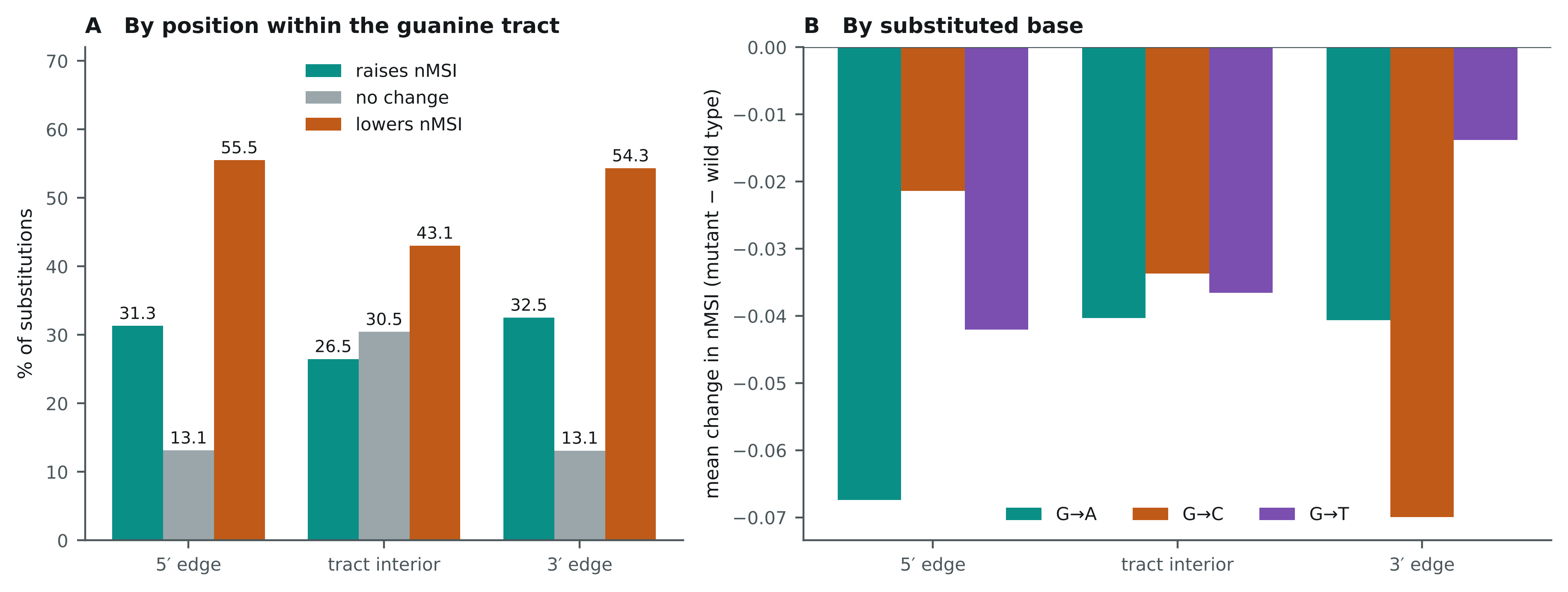
